# High-throughput STEM Tomography for Targeted Multiscale Volume Imaging

**DOI:** 10.64898/2026.11.27.769647

**Authors:** Sihui Elisa Chen, Pedro Machado, Juan Manuel Battagliotti, Paolo Swuec

**Affiliations:** Cryo-Electron Microscopy Unit, National Facility for Structural Biology, Human Technopole, Milan, Italy; Bioimage Analysis Unit, National Facility for Data Handling and Analysis, Human Technopole, Milan, Italy

**Keywords:** meso-scale imaging, volume EM, STEM tomography, electron tomography data processing

## Abstract

Large-volume electron microscopy (large-vEM) enables imaging of large cellular volumes at lower resolution, whereas transmission electron microscopy (TEM) tomography achieves higher resolution in limited volumes. Here, we introduce meso-volume imaging, an intermediate regime between TEM tomography and large-vEM that combines expanded lateral coverage with improved axial resolution to preserve cellular context at sub-organelle resolution. We implement this through an end-to-end scanning transmission electron microscopy (STEM) tomography workflow for resin-embedded sections, acquiring individual tomograms in 26±4 min. We show that the workflow can be applied across diverse biological specimens prepared by established EM protocols with minimal adjustment. We then adapted cryo-electron tomography restoration and denoising methods to STEM tomography, enabling downstream processing tailored to biological questions. We showcase the workflow through restoration-assisted segmentation and quantitative analysis of actin networks. This workflow repositions STEM tomography as a high-throughput method for targeted, multiscale volume imaging and quantitative analysis of resin-embedded samples.

## Main

Electron microscopy (EM) enables visualization of cellular ultrastructure at nanometer resolution, yet many biological questions require imaging across spatial scales, from tissue organization to sub-organelle architecture. Volume electron microscopy (vEM) has greatly expanded the accessible imaging volume, but requires trade-offs among volume, resolution, throughput and specimen preparation (Deerinck et al., 2010; Denk & Horstmann, 2004; Hua et al., 2015; Maiellano et al., 2023; Micheva & Smith, 2007; Peddie et al., 2022; Peddie & Collinson, 2014; Radulović et al., 2022). Large-vEM workflows generally prioritize coverage, whereas transmission electron microscopy (TEM) tomography resolves fine ultrastructural features within comparatively small volumes (Hua et al., 2015; Kuipers et al., 2016; Phan et al., 2009; Xu et al., 2017). A broadly accessible approach that bridges these regimes while supporting quantitative analysis of sub-organelle features remains needed.

Scanning transmission electron microscopy (STEM) tomography enables non-destructive three-dimensional imaging of thick sections, combining the resolution of TEM tomography with an extended imaging depth. However, existing implementations are often low-throughput and tailored to specific samples or applications, limiting their transferability across laboratories and biological systems (Buerger et al., 2021; Hohmann-Marriott et al., 2009). The absence of a unified workflow spanning acquisition, reconstruction, and downstream analysis has constrained the broader use of STEM tomography for routine volume imaging (Loomba et al., 2026).

Here, we present an end-to-end STEM tomography workflow that enables acquisition of individual tomograms from diverse biological specimens prepared using established EM protocols in 26±4 min. By extending the lateral (x,y) field of view (FOV) while exploiting the improved axial (z) resolution of STEM tomography, the workflow expands the accessible three-dimensional imaging volume. The resulting reconstructions occupy an intermediate scale between TEM tomography and large-vEM; we refer to this regime as meso-volume imaging. Meso-volume datasets preserve cellular context while retaining sufficient resolution to resolve sub-organelle architecture (i.e. presynaptic vesicles, cytoskeleton).

To explore generated meso-volume data, we must adjust the downstream segmentation and quantitative analysis to a given sample type and/or biological question. Recent advances in cryo-electron tomography (cryo-ET) have enabled restoration and downstream analysis through self-supervised deep-learning approaches (Buchholz, Jordan, et al., 2019; Buchholz, Krull, et al., 2019; Kishore et al., 2026; Lehtinen et al., 2018; Liu et al., 2025; Tegunov et al., 2021; Tegunov & Cramer, 2019). We extend this computational framework to resin-embedded thick sections for restoration and denoising, using available tools like Warp Noise2Map, IsoNet2, cryoCARE and ICECREAM (Buchholz, Jordan, et al., 2019; Kishore et al., 2026; Liu et al., 2025; Tegunov & Cramer, 2019).

Since actin filaments approach the resolution limit of the specimen preparation (Belicova et al., 2021), we applied the workflow for semi-automated segmentation of cytoplasmic actin network in meso-volume data. The results showcase that fine sub-cellular features can be imaged while retaining a larger cellular volume. Together, this unified workflow establishes STEM tomography as a reliable approach for targeted meso-volume imaging of resin-embedded samples.

## Results

### STEM tomography supports rapid meso-volume acquisition of resin sections

We established a STEM tomography acquisition across biological specimens prepared using multiple established EM protocols and resin sections 200–1,000 nm thick (Fig. 1a-e and Supplementary Table 2). Imaging at 300 kV in microprobe mode with a 1.1-mrad probe-convergence semi-angle enabled tilt series acquisition across the evaluated thickness range while maintaining a depth of field that minimizes focus adjustments. high-angle annular dark-field (HAADF) images were acquired after focusing at 0° tilt, with only limited additional focusing and image tracking required during acquisition. Tilt series acquisition, spanning ±65° with a tilt increment of 1.5°, required an average of 26 minutes per dataset, considering the metadata timestamp of the first image to that of the last image, with tilt series times ranging 21 min–34 min (Supplementary Table 1).

**Fig. 1.**
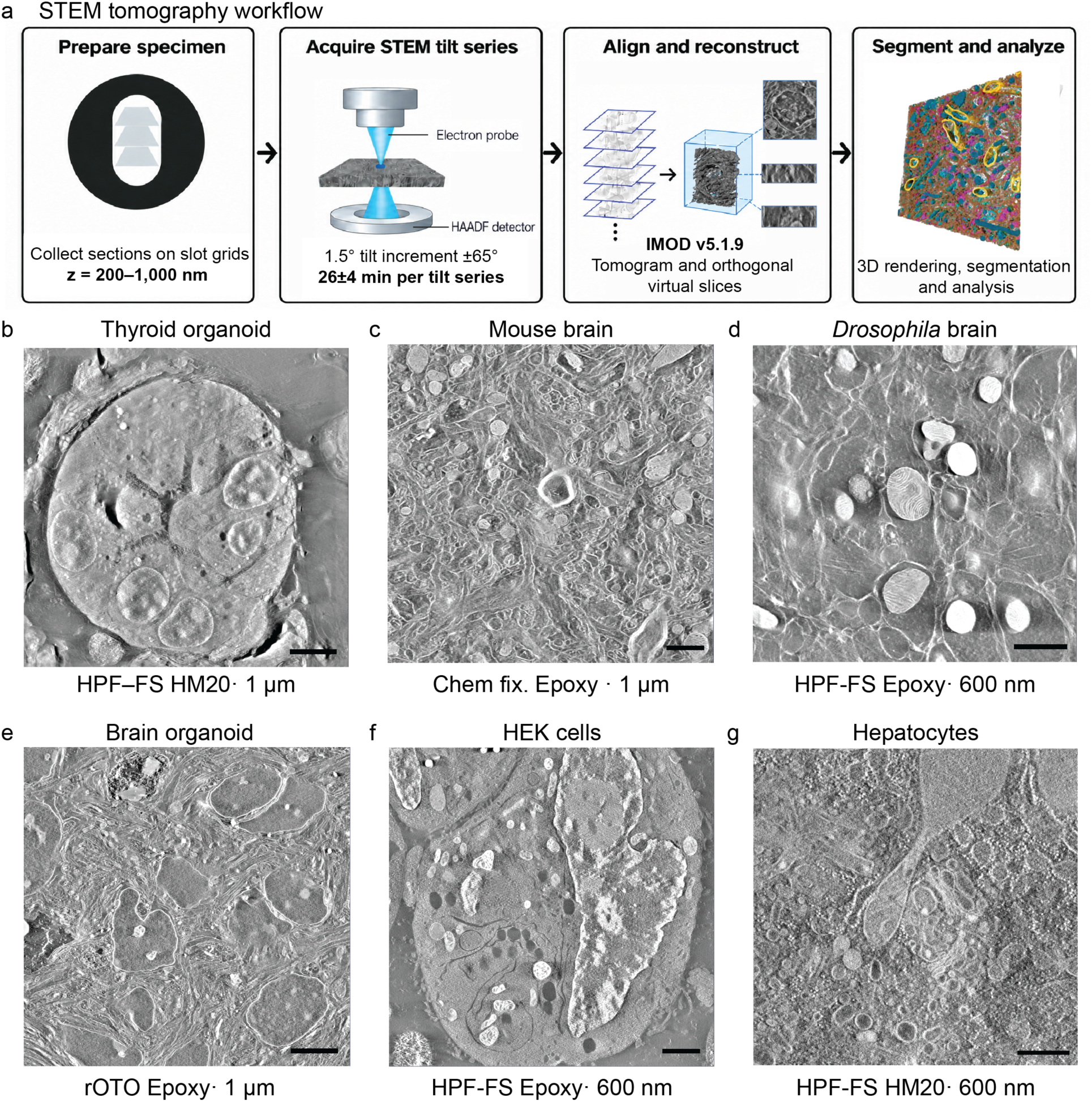
Workflow and example applications of meso-volume STEM tomography. **a,** Overview of the meso-volume STEM tomography workflow, comprising specimen preparation, tilt series acquisition using a HAADF detector, tilt series alignment and tomographic reconstruction, segmentation and 3D rendering. Resin-embedded sections 200 –1,000 nm thick were mounted on slot grids for STEM tomography. **b**–**g,** Virtual sections from reconstructed tomograms illustrating different biological specimens and sample-preparation approaches. **b,** Mouse thyroid organoid prepared by high-pressure freezing and freeze substitution; section thickness 1,000 nm; pixel size 8.5 nm. **c,** Mouse brain tissue prepared by chemical fixation and room temperature embedding; section thickness 1,000 nm; pixel size 2.0 nm. **d,** *Drosophila* brain tissue prepared by high-pressure freezing and freeze substitution; section thickness 600 nm; pixel size 1.5 nm. **e,** Mouse brain organoid prepared using a reduced osmium–thiocarbohydrazide–osmium (rOTO) protocol; section thickness 1,000 nm; pixel size 8.5 nm. **f,** HEK cells prepared by high-pressure freezing and freeze substitution; section thickness 600 nm; pixel size 1.5 nm. **g,** Primary mouse hepatocytes prepared by high-pressure freezing and freeze substitution; section thickness 600 nm; pixel size 0.7 nm. Scale bars, 5.0 µm (**b, e**); 2.0 µm (**f**); 1 µm (**c**, **d**); 0.5 µm (**g**).

Using these acquisition settings, no pre-irradiation was required (see Methods). We then assessed acquisition-induced section shrinkage by comparing nominal section thicknesses (200, 600, 800, and 1,000 nm) with the reconstructed z-dimensions of the tomograms (Supplementary Fig. 1a). Acquired tilt series were aligned by patch tracking, and tomograms were reconstructed by back-projection in IMOD (Mastronarde, 2005). The reconstructed z-dimensions were 196.05±34.75 nm for 200 nm sections (*n* = 7), 613.05±31.68 nm for 600 nm sections (*n* = *6*), 840.87±96.47 nm for 800 nm sections (*n* = 6), and 1,056.45±143.54 nm for 1,000 nm sections (*n* = 19) (mean ± s.d.). The differences between nominal section thickness and reconstructed z-dimension are consistent with sectioning variability and tomogram trimming and flattening.

In this study, meso-volume datasets were operationally defined as single fields of view with nominal geometric volumes of 1.8–2,401.0 µm³. Across the evaluated sampling conditions, pixel size ranged from 0.7 to 12.0 nm, and corresponding lateral FOV ranged from 3.0 × 3.0 to 49.0 × 49.0 µm. Assuming a nominal axial range, corresponding to section thicknesses from 200 to 1,000 nm, we calculated the nominal volume range as reported in Supplementary Table 3. This range allows sampling and FOV to match size, relative abundance, or complexity of the target structure.

### STEM supports reliable tomography at small and large fields of view

To evaluate STEM tomography relative to the established TEM tomography workflow, we acquired TEM and STEM tilt series from the same 200 nm thick sections of primary mouse hepatocytes on the same grid. Acquisition parameters were optimized independently for each modality. Because exact matching of FOV and pixel size was not possible, we selected the closest comparable FOVs and corresponding pixel sizes available for TEM and STEM.

To assess section warping, we used the mean residual from the fine-alignment step during IMOD reconstruction as a quantitative measure of alignment error. At smaller FOVs, TEM tilt series (Fig. 2a) and STEM tilt series (Fig. 2b) yielded reconstructed virtual slices with low mean alignment residuals (Fig. 2e). At larger FOVs, TEM (Fig. 2c) showed pronounced distortion in the reconstructed perinuclear region, whereas ultrastructural detail was retained in STEM (Fig. 2d) Mean alignment residuals differed among the four acquisition conditions (Kruskal–Wallis test, *P* = 4.15 × 10⁻⁶; Fig. 2e). Residuals for the FOV 15 μm (pixel size 3.7 nm) TEM condition were higher than those for the FOV 5 μm (pixel size 1.3 nm) TEM condition (adjusted *P* = 6.75 × 10⁻⁵), the FOV 6 μm (pixel size 0.7 nm) STEM condition (adjusted *P* = 1.30 × 10⁻⁴) and the FOV 12 μm STEM condition (adjusted *P* = 1.47 × 10⁻³; two-sided Mann–Whitney *U* tests with Holm correction).

**Figure 2.**
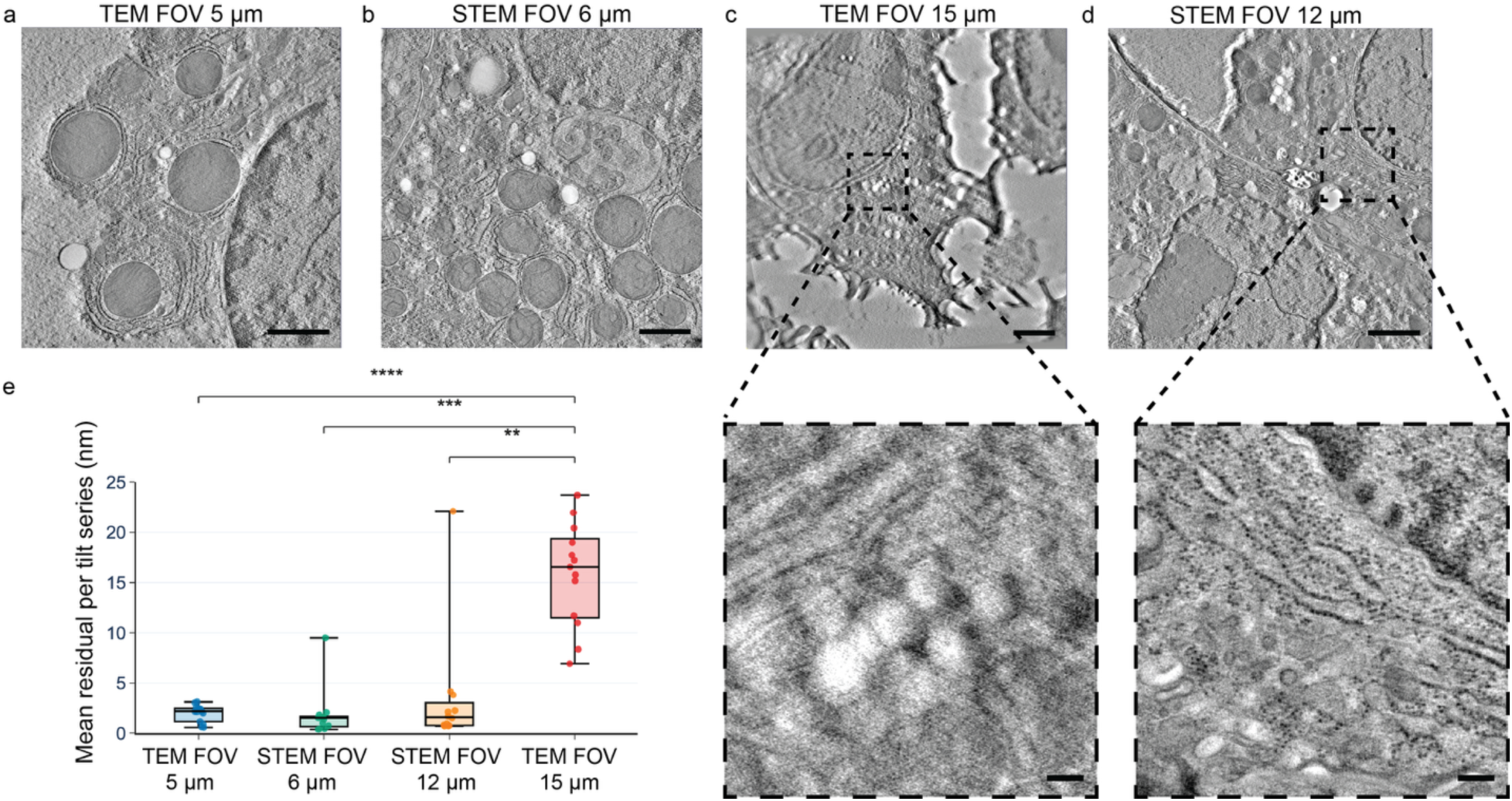
STEM tomography enables reliable low-magnification reconstruction. **a,b,** Representative virtual slices from TEM and STEM (inverted) tomograms acquired with 5 and 6 μm FOVs, respectively. **c,d,** Representative virtual slices from TEM and STEM (inverted) tomograms acquired with 15 and 12 μm FOVs, respectively. **e,** Mean alignment residual per tilt image for TEM and STEM tilt series acquired at the indicated FOVs. Points represent individual tilt series; box plots show the median (center line), interquartile range (box) and range (whiskers). *n* = 13 (TEM, 5 μm), 13 (STEM, 6 μm), 12 (STEM, 12 μm), and *n* = 13 (TEM, 15 μm) independent tilt series. Two-sided Kruskal–Wallis test followed by pairwise two-sided Mann–Whitney tests with Holm-adjusted *P* values. Scale bars, 0.5 μm (**a,b**); 2 μm (**c,d**); 200 nm (insets of **c,d**).

Consistent with these differences, post-reconstruction visual quality assessment classified 11 of 13 TEM tilt series acquired over a FOV 15 μm as poorly reconstructed (see Methods section for criteria), whereas all 12 STEM tilt series acquired over a FOV 12 μm (pixel size 3 nm) were classified as successful. Thus, in this same-grid technical comparison, independently optimized acquisition, STEM provided greater alignment stability and reconstruction success at larger FOVs. In addition, we further extended the FOV up to 49 μm with successfully reconstructed tomograms (Supplementary Table 3). By combining imaging of sections up to 1,000 nm thick with an extended lateral field of view, STEM tomography accessed larger volumes in both the lateral and axial dimensions than TEM tomography.

### STEM tomography enables high-throughput meso-volume acquisition

To reposition STEM tomography as a vEM method, we compared it with FIB–SEM, a well-established isotropic volume imaging modality. We first acquired a reference ultrastructural volume from a brain-organoid specimen block by FIB–SEM at 10 nm sampling. We then acquired a single STEM tomography FOV from the same specimen block at an 8.5 nm pixel size, selected to approximately match the reference volume (Fig. 3a–c and Supplementary Table 4).

**Fig. 3.**
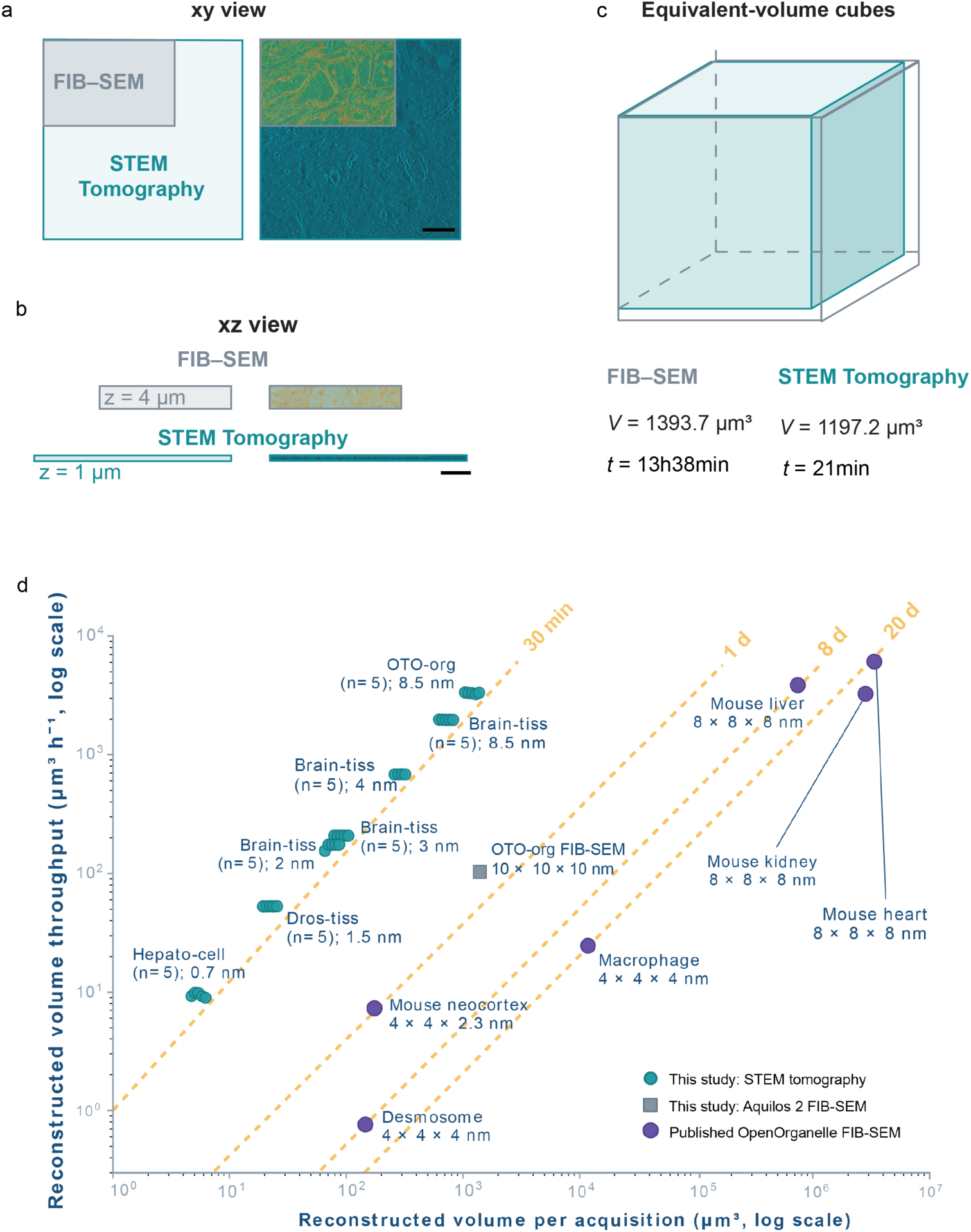
STEM tomography enables rapid meso-volume acquisition. **a,** Schematic (left) and volume rendering (right) comparing the lateral (x,y) FOV and **b,** depth (x,z) of the FIB–SEM and STEM tomography acquisitions. **c,** Acquired volumes represented as equivalent-volume cubes for comparison; original geometries and aspect ratios are not preserved. FIB–SEM and STEM tomography datasets yielded reconstructed volumes (*V*) of 1,393.7 µm³ and 1,197.2 µm³, respectively. Reconstructed volume of mouse brain organoid acquisition time (*t*) was 13 h 38 min by FIB–SEM and 21 min by STEM tomography **d**, Reconstructed volume per acquisition versus reconstructed-volume throughput, calculated as reconstructed volume divided by acquisition duration. Dashed diagonal lines indicate equal acquisition durations. Teal circles indicate individual completed STEM tilt series acquisitions from this study; the grey square indicates the Aquilos 2 FIB–SEM acquisition from this study; and purple circles indicate published OpenOrganelle FIB–SEM datasets. Nominal sampling is shown beside each dataset. STEM tomography acquisitions from this study spanned reconstructed volumes of 5.4–1,197.2 µm³; *n* indicates the number of acquisitions for each condition. Scale bars, 5 µm (**b, c**).

Sample geometries differed due to the nature of the imaging technologies and their required specimen preparation specifications: FIB–SEM covered a 23.12 × 15.07 µm field over a 4 µm sampled depth, STEM tomography covered a 34.6 × 34.6 µm field across a 1,000 nm thick section (Fig. 3a, b). A FIB–SEM volume of 1,393.7 µm³ was acquired in 13 h 38 min, while a STEM tomography volume of 1,197.2 µm³ only took 21 min for acquisition (Fig. 3c). STEM tomography generated a comparable volume, at finer nominal sampling in a substantially shorter acquisition cycle. STEM tomography covered a 3.44-fold larger projected area and reconstructed 86% of the FIB–SEM volume in ≤2.57% of the acquisition time, resulting in a 33.5-fold higher volume throughput. FIB–SEM provided continuous sampled depth and isotropic voxel sampling through 400 destructive milling and imaging cycles, whereas STEM generated the reconstruction from a tilt series without material removal (Supplementary Table 4).

To place this direct comparison in a broader context, we next compared STEM tomography reconstructed volume throughput (i.e. reconstructed volume per acquisition time), with the in-house FIB–SEM dataset and selected published OpenOrganelle FIB–SEM datasets (Fig. 3d and Supplementary Table 5). Individual STEM acquisitions, pixel size spanning 0.7–8.5 nm, generated reconstructed volumes ranging 5.4–1,197.2 µm³. Across the STEM conditions evaluated, tilt series duration varied only modestly, from 21 to 34 min per acquisition, independently from pixel size, section thickness and reconstructed volume (Supplementary Table 1). The OpenOrganelle FIB–SEM datasets encompassed substantially larger volumes but reported acquisition durations of 1–36 days (large variations related to different resolution and volume combinations).

Across imaging volumes ranging from tens to thousands of µm³, STEM tomography provided the highest reconstructed-volume throughput among the datasets compared, bridging high-resolution ultrastructural imaging and cellular scale volume coverage.

### A multiscale imaging strategy enables targeted STEM tomography

To enable multiscale targeting for STEM tomography, we developed a hierarchical imaging workflow (Fig. 4a–d). A low-magnification two-dimensional (2D) STEM montage was first acquired to identify a region of interest in a tissue section (Fig. 4a, green box). An intermediate-magnification overview showing cellular details was then used to select a sub-region for tomographic acquisition (Fig. 4b, blue box). A higher-sampling STEM montage tilt series was subsequently collected from this preselected area (Fig. 4c). The resulting dataset enabled three-dimensional (3D) rendering and organelle classification of the black-boxed sub-region in Dragonfly (Fig. 4d, e). The total segmented volume of each class is displayed in µm³, together with its percentage of the total segmented volume. With the multiscale strategy, the same section is repeatedly irradiated with electrons at different magnifications. Depending on the size and structural complexity of the selected regions, tilt series can be acquired as a single FOV or as a montage. To determine whether repeated electron irradiation affected section integrity, we acquired tilt series from the same FOV up to five times. Repeated acquisition caused negligible section warping and thinning, as assessed by middle-surface deformation, tilt angle alignment mean-residuals and reconstructed-volume thickness (Supplementary Fig. 2). Collectively, these results establish that STEM tomography can support repeated targeted 2D and 3D acquisitions across magnifications, enabling multiscale imaging within the same section.

**Fig. 4.**
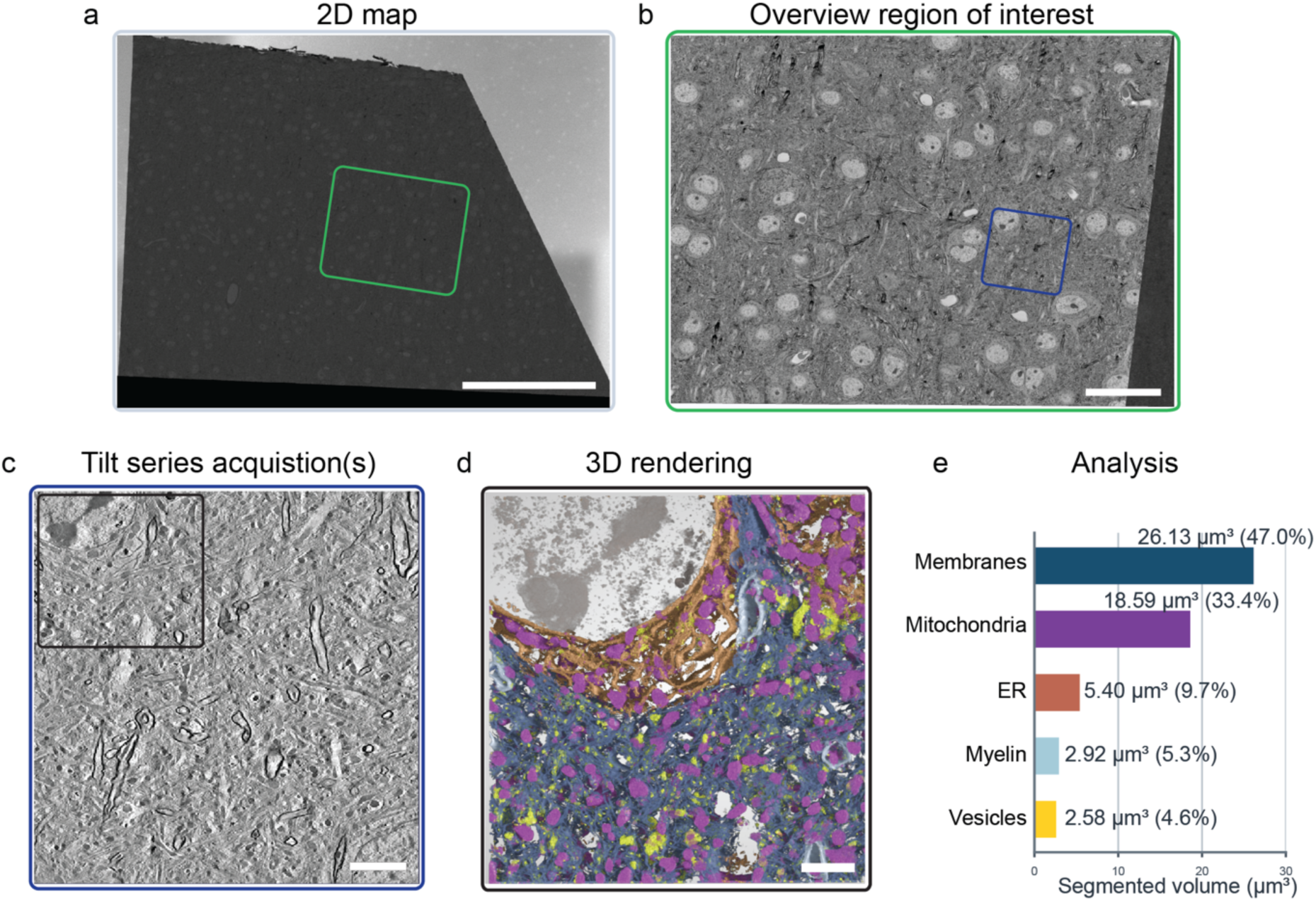
Multiscale targeting workflow for STEM tomography. **a,** Low magnification 2D STEM map of a 1,000 nm thick mouse brain tissue section, used to identify a region of interest (green box). **b,** Overview of the selected region, with the area chosen for tomographic acquisition indicated by a blue box. **c,** Higher sampling STEM montage tilt series acquired from the preselected sub-region. **d,** 3D rendering and segmentation of the black-boxed sub-region, generated in Dragonfly. **e,** the total segmented volume of each class is reported in µm³ together with its percentage of the total segmented volume. Legend: membranes, blue; mitochondria, purple; endoplasmic reticulum (ER), orange; vesicles, yellow; myelin sheaths, light blue. Scale bars, 200 μm (**a**); 25 μm (**b**); 1 μm (**c**); 2 μm (**d**).

### Paired reconstructions enable cryo-ET-inspired restoration and denoising of STEM tomograms

To expand the post processing options, we developed a computational workflow that enables cryo-ET-derived restoration and denoising tools to be applied to resin-embedded sections. Tilt images and acquisition metadata were organized to meet Warp’s processing requirements (Tegunov & Cramer, 2019) (Fig. 5a). As the first step, we developed a GUI that accepts the MRC stacks and MDOC files generated by the microscope, exports each tilt as an individual TIFF image, updates the image paths in the MDOC file, provides previews for verifying the correspondence between images and tilt angles, and extracts the tilt-angle lists (Kishore et al., 2026).

**Fig. 5.**
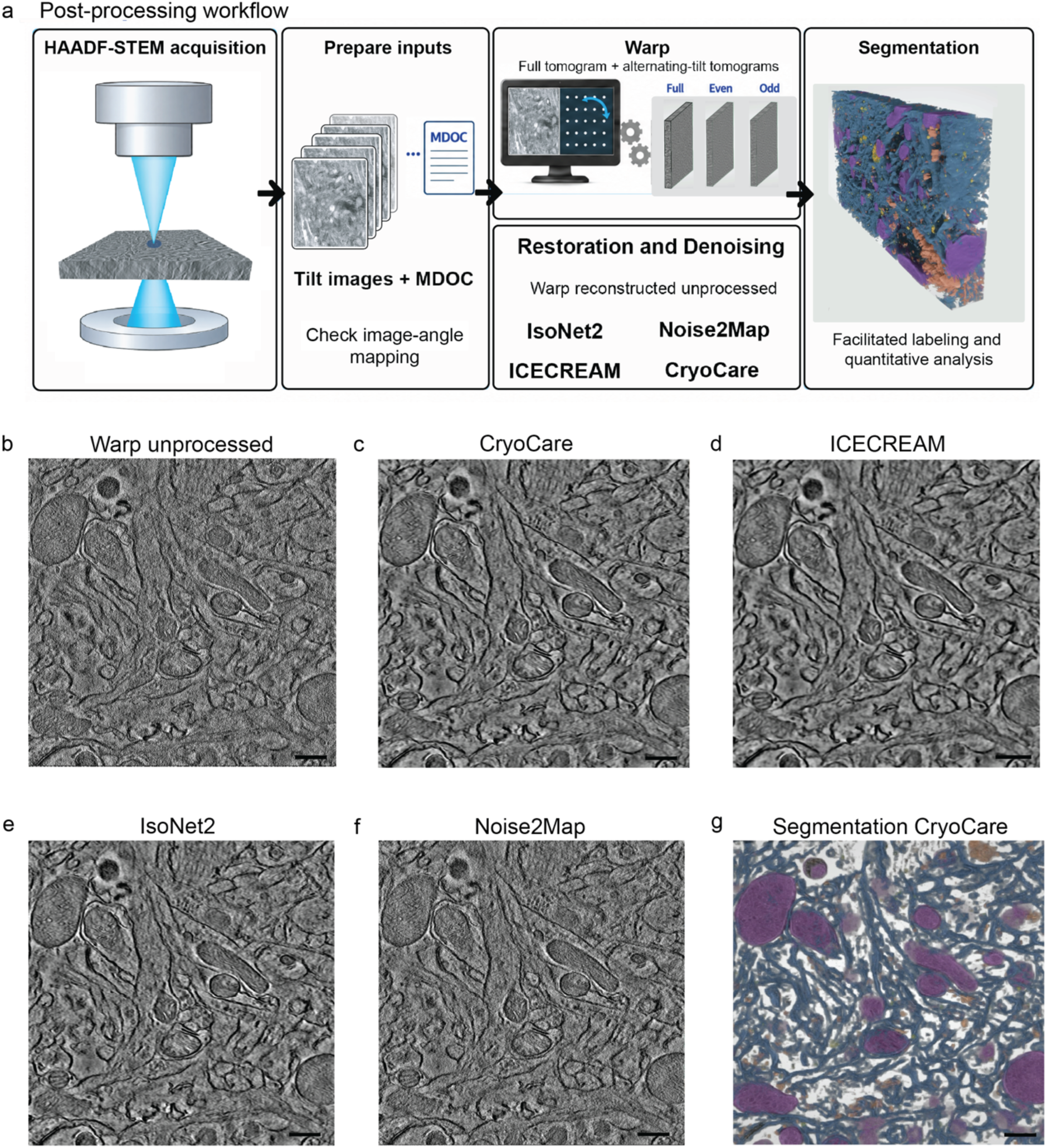
Workflow for STEM tomography reconstruction, restoration, denoising, and segmentation. **a,** Resin-embedded sections are imaged by STEM while maintaining the same imaging settings. The resulting tilt images and associated MDOC metadata are prepared and checked for correct image-angle correspondence before tomographic reconstruction in Warp. Full tomograms and alternating-tilt half tomograms are generated to provide the inputs required for subsequent restoration and denoising. Restored volumes are obtained using complementary approaches including cryoCARE, ICECREAM, IsoNet2, and Warp Noise2Map. Restoration and denoising improve tomogram quality by enhancing structural contrast and reducing noise, thereby facilitating the identification of cellular features and enabling more reliable three-dimensional segmentation and downstream quantitative analysis. **b,** a representative region of the unprocessed Warp reconstruction is compared with the corresponding outputs from **c,** cryoCARE, **d,** ICECREAM, **e,** IsoNet2 and **f,** Warp Noise2Map. All methods were applied to the same input region (inverted contrast). **g,** 3D rendered cryoCARE data shown as an example of downstream analysis and segmentation, not as a preferred algorithm. Scale bars, 500 nm (**b**–**g**). Legend: vesicles, yellow; endoplasmic reticulum, orange; mitochondria, purple; membranes, blue.

Unlike dose-fractionated cryo-ET data, each tilt in our STEM series was recorded as a single projection rather than as a movie of successive frames. We therefore generated paired inputs computationally from the aligned tilt series: we reconstructed one full tomogram in Warp using all projections and two half tomograms using complementary even- and odd-tilt subsets (Fig. 5a). Both half tomograms represented the same specimen volume, but each was reconstructed from a different set of tilt angles and therefore contained distinct noise and angular-sampling patterns. This approach generated paired reconstructions from the existing data, enabling denoising methods to learn shared structural information from two noisy observations without a clean reference volume (Lehtinen *et al*., 2018; Buchholz *et al*., 2019) or additional acquisition.

We applied the complete restoration workflow to the aligned reconstructions using cryoCARE, Warp Noise2Map, IsoNet2 and ICECREAM (Buchholz, Jordan, et al., 2019; Kishore et al., 2026; Liu et al., 2025; Tegunov & Cramer, 2019) with the paired inputs and method-specific configurations required by each approach. Fig. 5b–f compares the same region of the unprocessed Warp reconstruction and the corresponding outputs from all four methods. Membrane profiles, vesicular structures, and filamentous features were visible in the unprocessed tomogram, although the volume contained substantial granular background noise. Each method modified the balance between noise suppression, contrast, and fine-detail preservation, with differences in background texture and structural visibility across the outputs. These matched comparisons demonstrate how the workflow supports the application and side-by-side evaluation of multiple restoration strategies on the same STEM dataset (Fig. 5 b–f).

We used the cryoCARE restored volume for analysis and segmentation (Fig. 5a, g). Dragonfly was used here for visualization and segmentation of ground truth with an Otsu local threshold brush tool. A U-Net ++ model was trained until convergence, and the resulting labels are 3D rendered in Fig. 5g (vesicles, yellow; endoplasmic reticulum, orange; mitochondria, purple; membranes, blue).

To further assess the changes in structural visibility observed in Fig. 5c, we compared matched mitochondrial, vesicular and membrane-containing regions across the restoration outputs, unprocessed Warp and conventional IMOD reconstructions (Mastronarde & Held, 2017) (Supplementary Figs. 3–4). All four methods increased apparent contrast-to-noise ratio (CNR) relative to unprocessed Warp, with increases of 1.65–6.42-fold across the three regions (Supplementary Table 6). CryoCARE, IsoNet2 and ICECREAM also showed higher apparent CNR than the independently reconstructed IMOD volume, whereas Warp Noise2Map values overlapped those of IMOD. These measurements complement the visual comparisons by demonstrating improved local contrast in the examined dataset.

### Restoration-assisted segmentation resolves actin networks in targeted STEM tomograms

We showcase the previously described restoration tools for improved visualization and semi-automated segmentation of cytoskeletal actin. The aim was to prepare segmentation-ready data with minimal manual annotation for ground truth generation. We first compared tomograms denoised using cryoCARE, Warp Noise2Map, IsoNet2 and ICECREAM. Qualitative inspection focused on microvilli, whose cores contain well-organized, parallel actin-filament bundles, enabled the comparison of filament signal and continuity across restoration outputs (Supplementary Fig. 5). Three tomograms (Fig. 6a–c) were denoised using ICECREAM, which enabled fast labeling with thresholding, followed by 3D rendering (Fig. 6e-g, Supplementary Video 1) and segmentation. The resulting volumes were used to assess actin organization across distinct sub-cellular contexts: microvilli (Fig.6a), apical regions (Fig. 6b), junction regions (Fig. 6c).

**Fig. 6.**
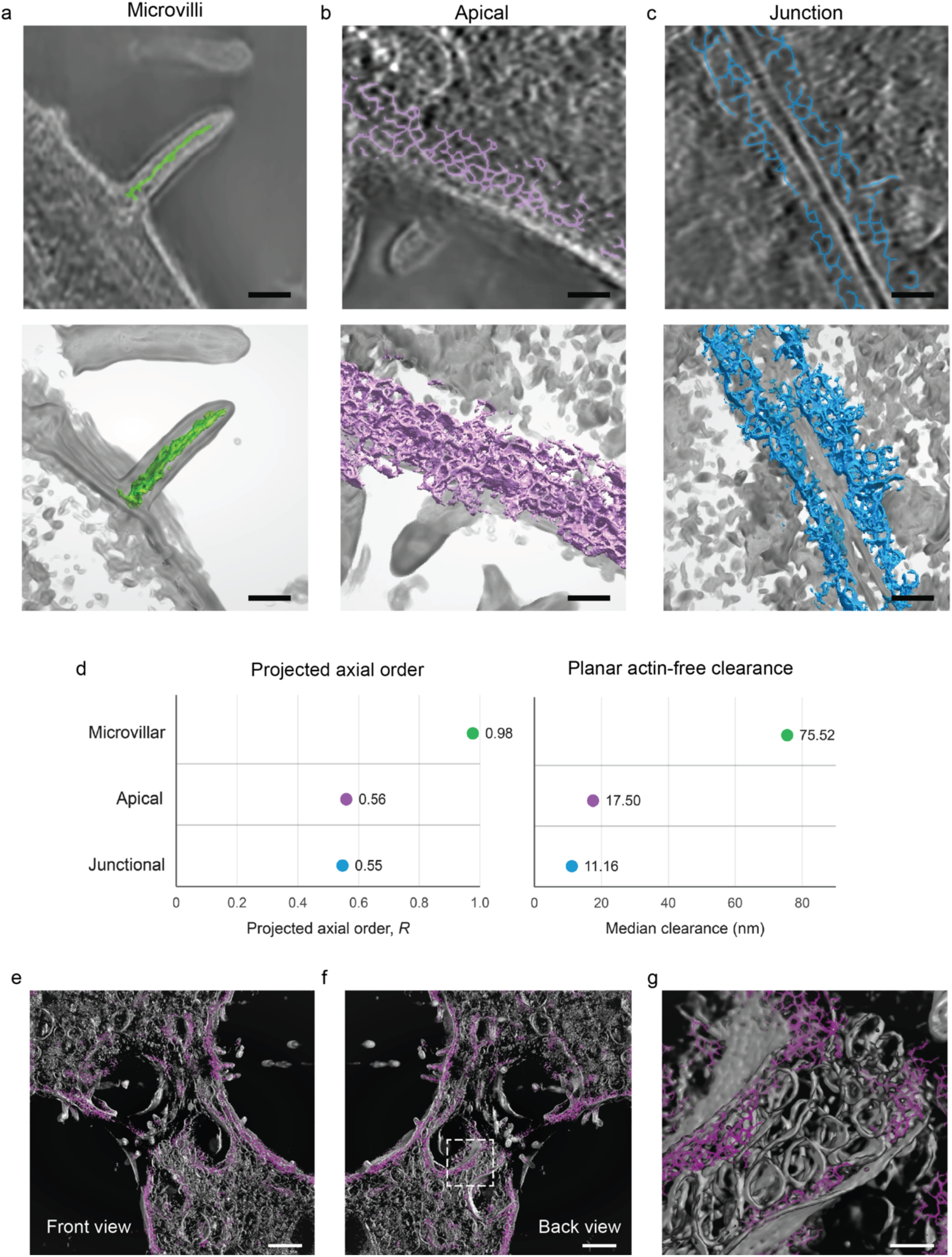
Restoration-assisted segmentation of actin networks in targeted resin-embedded section STEM tomograms. **a**–**c,** ICECREAM-restored tomographic slices (top) and corresponding three-dimensional renderings (bottom) from three distinct tomograms of microvillar (**a**, green), apical (**b**, purple) and junction (**c**, blue) regions of mouse primary hepatocytes. Segmented actin is highlighted in the restored tomograms in the upper panels and shown as meshed volume in the lower panels. **d,** projected axial order (R; left) and median planar actin-free clearance (right) in selected microvillar, apical and junctional regions. Each point represents the summary measurement for one analyzed region; colors correspond to **a–c**. Clearance is expressed in nanometers. **e,** Front (left) and **f,** back (right) views of the same cellular volume (grey), with actin 3D mesh (magenta). Inset **g,** depicts fine architecture of the segmented actin meshwork within surrounding ultrastructure. Scale bars, 100 nm (**a**–**c, g**); 500 nm (**e**,).

To illustrate a downstream quantitative analysis, we measure projected axial order (R); and median planar actin-free clearance in selected microvillar, apical and junctional regions (Fig. 6d). The microvillar region combined the strongest projected alignment (R = 0.98) with the largest median clearance (75.52 nm). The apical and junctional regions showed similarly lower projected axial order, but differed in clearance, which was smaller in the junctional region (11.16 nm) than in the apical region (17.50 nm). These measurements describe complementary aspects of projected actin organisation, distinguishing alignment and actin-free space within the selected regions. Together, these examples demonstrate how restoration-assisted segmentation can support quantitative descriptions of actin organization within its sub-cellular context.

## Discussion

Broadly adopted best practices for STEM tomography of biological specimens remain limited (Hohmann-Marriott *et al*., 2009; Rachel *et al*., 2020; Sousa *et al*., 2011). This has contributed to application-specific acquisition strategies and limited broader adoption of STEM tomography. The application of STEM tomography has also been constrained by the time required for individual tilt series acquisitions (Rachel et al., 2020; Yakushevska et al., 2007). Here, we established a STEM tomography workflow spanning acquisition, reconstruction, restoration, and downstream analysis. This core strategy supported reliable reconstruction across diverse biological specimens prepared using established EM protocols, requiring minimal adjustment of autofocus, tracking parameters and camera length.

We established a 300 kV HAADF-STEM configuration with a small probe-convergence semi-angle, that combined with heavy-metal contrast introduced during specimen preparation, enabled rapid imaging of thick resin sections. The small convergence semi-angle increased the depth of focus, helping preserve structural details as the effective specimen thickness increased at high-tilt (Aoyama et al., 2008; Egerton et al., 2023; Sousa et al., 2011). Operation at 300 kV supported electron transmission through thick sections, while the presence of heavy-metal staining made HAADF imaging particularly suitable due to its sensitivity for Z-contrast. Together, these settings allowed autofocus to be performed at 0° with minimal subsequent iterations, reducing refocusing overhead time and supporting complete tilt series acquisition in 26±4 min. Contrary to previous reports, no pre-irradiation of resin sections was required for a stable tilt series (Cserép et al., 2018; Heinz et al., 2025; Rachel et al., 2020; Yakushevska et al., 2007). Downstream analysis of the reconstructed Z-dimensions agreed with nominal section thicknesses within the variability expected from sectioning, tomogram trimming and post processing (Supplementary Fig. 1). Moreover, we reported minimal section warping under the electron beam, without compromising electron dose and signal (Supplementary Fig. 2). Collectively, the combination of fast scan times, fewer image overheads and low beam-induced section damage creates the conditions for a high-throughput targeted and multiscale volume imaging strategy.

The comparisons between TEM tomography, FIB–SEM and STEM tomography help define the operating domain of our approach. TEM tomography remains well suited to high-resolution analysis of restricted volumes, particularly in thinner sections, but its performance is compromised in thicker resin sections (Rachel *et al*., 2020). By adapting the best practices in TEM and STEM tomography, STEM imaging retained better alignment stability and reconstruction success at extended lateral fields, meanwhile TEM performance declined (Fig. 2).

We then compared FIB–SEM and STEM tomography using the same specimen preparation and targeting similar volumes and resolutions. This illustrates that STEM tomography is advantageous when lateral sampling and speed are needed. To contextualize STEM tomography within vEM state-of-the-art, we compared STEM tomography throughput with published OpenOrganelle FIB–SEM datasets. While FIB–SEM remains advantageous for continuous large-depth, isotropic volumes (Xu et al., 2017), STEM tomography outperforms throughput and nominal sampling. Together, these analyses reposition STEM tomography in the vEM landscape, between TEM tomography and large-volume FIB–SEM.

Although serial section TEM tomography is conventionally included as vEM method, STEM tomography is not conventionally positioned as a distinct modality within the vEM community, even when applied to serial sections (Buerger et al., 2021; Maiellano et al., 2023; Peddie et al., 2022; Peddie & Collinson, 2014). Conversely, cryo-ET is frequently discussed within, or alongside, vEM despite its more restricted imaging volumes and depth. Here, we use the term *meso-volume* descriptively to refer to targeted reconstructions from tens to thousands µm³. Meso-volume bridges the gap between retaining sufficient cellular context for a biological question and preserving sampling suitable for analysis of fine sub-organelle architecture. For example, questions requiring complete reconstruction of whole cells, neuronal processes, or long-range connectivity are better addressed by continuous large-vEM approaches. By contrast, we showed that targeted quantification of presynaptic vesicle number and distribution across selected boutons could benefit from the fine sampling, local organelle context and fast output provided by STEM tomography (Fig. 4d and Fig. 5).

Together, these features reposition STEM tomography from a specialized method for isolated high-resolution data towards a practical approach for targeted volume imaging. Combined with multiscale survey imaging, the short acquisition cycle enables tomography to be directed towards selected regions across grids and biological samples, rather than committing acquisition time to a single continuous volume. This provides a practical route for collecting multiple targeted datasets for comparative ultrastructural studies across different specimens.

Beyond the acquisition settings, the workflow remained compatible with established TEM tomography processing routes and analysis tools (Mastronarde & Held, 2017). In addition, we explored restoration and denoising tools developed for cryo-ET to resin-embedded sections. Denoised tomograms improved image quality and accelerated training label generation, enabling automated segmentation of larger datasets for quantitative studies previously constrained by manual annotation. Resin-embedded section STEM differs from cryo-ET in image formation. Consequently, the Contrast Transfer Function (CTF) model used in conventional cryo-ET, and the associated phase-flipping correction, are not applicable to STEM data. STEM-adapted pipelines should thus omit conventional CTF correction and phase flipping while retaining appropriate reconstruction and restoration steps.

We selected cryoCARE, Warp Noise2Map, IsoNet2 and ICECREAM for their well-documented implementations (Buchholz, Jordan, et al., 2019; Kishore et al., 2026; Liu et al., 2025; Tegunov & Cramer, 2019). These methods address limitations that affect tomogram reconstruction quality, including missing-wedge-associated anisotropy and charge accumulation. In particular, IsoNet2 and ICECREAM reduce missing-wedge artifacts alongside noise.

All four methods increased apparent CNR relative to unprocessed Warp reconstruction in mitochondrial, vesicular and membrane-containing regions, supporting improved local structural visibility. The magnitude of this increase varied between outputs, highlighting the value of combining quantitative contrast measurements with visual assessment of features relevant to the biological question. For organelle organization, useful criteria include separation of neighboring compartments and preservation of membrane boundaries (Supplementary Figs. 3 and 4). For vesicular structures, retention of small profiles and their geometry may be more important. Cytoskeletal analysis requires assessing filament continuity through successive slices while checking for merging of adjacent filaments or apparent connections. By integrating multiple restoration routes within a shared reconstruction workflow, we enable direct comparison of corresponding regions and selection of the method best suited to each downstream task and scientific question.

Actin segmentation showcased how the combined imaging and post processing workflow enables quantitative analysis of fine sub-cellular structures. Among the evaluated restoration methods, ICECREAM was selected because it uniquely supported semi-automated segmentation of actin-rich regions, including microvilli and apical and junctional domains. This enabled extraction of projected axial order and planar actin-free clearance (Fig. 6a–d), revealing regional differences in actin organization. Our workflow combines access to fine actin structures with the spatial coverage needed to relate local architectural measurements to the broader cellular distribution of actin.

Taken together, these findings reposition STEM tomography from a specialized method for isolated, high-resolution datasets to a practical approach for high-throughput targeted meso-volume imaging. By coupling multiscale targeting with rapid, transferable acquisition settings, task-guided restoration and quantitative downstream analysis, the workflow enables fine ultrastructural organization to be measured across biologically selected volumes while retaining sufficient cellular context.

## Methods

### Simplified reduced OTO protocol

Brain organoids were kindly donated by N. Kabelic’s laboratory and cultured as previously described (Don et al., 2026) and prepared as previously described by (Kim et al., 2020). Briefly, organoids were fixed in 2.5% formaldehyde and 2.5% glutaraldehyde in 0.1 M sodium-cacodylate buffer (EMS) for 1h. They were then washed in 0.1 M sodium-cacodylate buffer, followed by post-fixation 1% OsO4 reduced with potassium ferrocyanide for 1h. The samples were washed thoroughly in 0.1 M sodium-cacodylate buffer and incubated in 0.3% thiocarbohydrazide for 30 min. After another wash cycle in sodium-cacodylate buffer, the samples were incubated in 1% OsO4 in 0.1 M sodium-cacodylate buffer for 30 min. Following the second osmium step, the samples were washed in distilled water and incubated in 1% uranyl acetate overnight. Subsequently, the samples were dehydrated in a graded series of ethanol and embedded in Epoxy resin and polymerised at 60°C for 72h (Mironov et al., 2025).

### High pressure freezing

Mouse primary hepatocytes were donated by M. Zerial’s laboratory. Primary hepatoblasts isolated from embryonic livers from timed-pregnant (E14.5) wild-type mice C57BL as previously described by (Belicova et al., 2021). Hepatoblasts were grown on gold plated sapphire disks, upon differentiation into hepatocytes, cells were high pressure frozen in media using a Leica EM ICE. The animal procedures leading to the collection of the embryos were conducted under authorization No. E5FC2.N.ZWE, issued by the Italian Ministry of Health following the favourable opinion of the Human Technopole Animal Welfare Body (OPBA), in accordance with Italian Legislative Decree 26/2014 and Directive 2010/63/EU.

Thyroid organoids were kindly donated by F. Coscia’s laboratory. Thyroid organoids were cultured as previously described (Antonica et al., 2012). Organoids were transfer into 6 mm gold plated A carriers (200/100 µm) already coated with 1-hexadecene. A 6 mm B carrier (flat/300 µm) is placed on top, so that a 200 µm chamber is created avoiding air bubbles. The organoids were high pressure frozen in media using a Leica EM ICE. After high pressure freezing, the samples were stored in liquid nitrogen until freeze substitution.

### Freeze substitution

Mouse primary hepatocytes monolayer and thyroid organoids were transferred to a Leica AFS2 machine and freeze substituted in a cocktail consisting of 0.10% uranyl acetate, 0.01% glutaraldehyde, and 1.00% water in glass distilled acetone (10015, EMS). Briefly, samples were incubated at -90°C in the cocktail, washed in glass distilled acetone, infiltrated in a graded series of Lowicryl HM20 (14340, EMS) and polymerised at -25°C under UV light. Incubation times and temperatures slopes were adjusted according to the volume of the samples.

### Pre-embedded resin blocks

Pre-embedded resin blocks containing mouse brain tissues were kindly donated by M. Fracolini’s laboratory. Specimens were prepared as previously described by (Colombo et al., 2021; Maiellano et al., 2023). Pre-embedded resin blocks containing Drosophila brain tissue and HEK cells were kindly donated by Electron Microscopy Facility of Istituto Italiano di Tecnologia. Specimens were prepared as previously described in Kirschning et al., 1998.

### Sectioning

Carriers and sapphires were detached from resin blocks coming from the freeze substitution workflow using thermal shock. The blocks were trimmed with razor blades and/or trimming diamond knife 90° (Diatome). Section thickness was selected depending on the necessary sampling for each sample and ranged from 200−1,200 nm. 200 nm range sections were collected using an Ultra 35° diamond knife (Diatome), while for thicker sections a Histo diamond knife (Diatome) was preferred.

Sections were collected on formvar-carbon 2×1 mm slot grids (FF2010-Cu-TH, EMS) for TEM and STEM tomography.

### Post staining

For samples that required resolving sub-organelle features such as actin cytoskeleton, the grids were post stained with Reynold’s lead citrate (L037 TAAB) for 5min and washed in distilled water.

### Grid coating

For high stability under the electron beam, sections on slot grids were freshly coated with 5 nm carbon using a Leica ACE600 coater. When sections were thicker than 600 nm, coating with 3 nm gold on the opposite side to where the sections were collected, was performed for additional stability.

### TEM tilt series acquisition

TEM tilt series were acquired on a Thermo Scientific Spectra 300 running at 300 kV and equipped with a Ceta S using SerialEM (Mastronarde, 2005) and Thermo Scientific Tomography software (version 5.26.0.12329). TEM tilt series ranged from ±60 with 1° increment and each frame was collected 4096×4096 pixels with 0.5 s exposure time. Thermo Scientific Tomography software was used with a bidirectional tilt series acquisition scheme and SerialEM (version 4.2.16) for continuous tilt acquisition.

### STEM tilt series acquisition

STEM tilt series were acquired on a Thermo Scientific Spectra 300 running at 300 kV in STEM mode, microprobe with a convergence semi-angle of 1.1mrad, large angle-range setting, using SerialEM (Mastronarde, 2005) and Thermo Scientific Tomography software. STEM tilt series ranged from ±65 with 1.5° increment using a Fischione Instruments Advance Tomography holder Model 2020, and each frame was collected on a Fischione Model 3000 HAADF detector 4096×4096 pixels, 0.5 µs dwell time (camera length adjusted different samples, range 110-175 cm). Thermo Scientific Tomography software version 5.26.0.12329 was used with a bidirectional tilt series acquisition scheme and SerialEM version 4.2.16 for continuous tilt acquisition and montages.

### FIB–SEM volume imaging

The FIB-SEM acquisition was done in a Thermo Scientific Aquilos 2 with Thermo Scientific Auto Slice and View software ASV v5.10. The FIB milling was done at 30 kV with a current of 1 nA. SEM imaging was done at 2.0 kV and a beam current of 400 pA using the in-lense backscattered electron detector (T1). The voxel size was 10 by 10 by 10 nm, with a dwell time of 2 μs.

### Tomography reconstruction with IMOD

For comparison of TEM and STEM imaging strategies, tilt series were reconstructed using IMOD version 5.1.9 using patch tracking for fine alignment (Mastronarde, 2005, 2008; Mastronarde & Held, 2017). The alignment log files were used to measure TEM vs STEM beam induced sample warping at the most comparable FOVs and pixel sizes, as well as over several iterations of imaging over the same coordinates (Supplementary Fig. 2). Following reconstruction, we visually inspected each tomogram for a qualitative assessment of reconstruction success. This inspection was performed by scrolling through successive slices along the Z-axis. Tomograms were considered poorly reconstructed when we observed apparent lateral shifts or oscillations of image features between consecutive Z-slices, rather than a smooth progression through the reconstructed volume. This behaviour was interpreted as an indication of reconstruction artifacts or misalignment.

### Tomogram warping analysis

Tomogram surface models were generated using the IMOD software package (Mastronarde, 2005, 2008; Mastronarde & Held, 2017) with *findsection* -si 200,200,10, which specifies the X, Y and Z dimensions, in input voxels, of the boxes used to measure image statistics. The resulting models have an 18-by-18 sampling grid, with valid paired upper and lower section boundaries at 262–317 positions per model. At each valid position, we took the midpoint between those boundaries as the section’s middle-surface height. A separate best-fitting plane was subtracted from each acquisition’s middle surface to remove its overall tilt (Supplementary Fig. 2a).

For the plotted data in Supplementary Fig. 2b, 229 x–y positions have valid middle-surface heights in all five models. At each of those positions, we subtract the plane-corrected acquisition-1 height from the corresponding height in acquisition *i*. We square these 229 differences, average them, and calculate as follow:

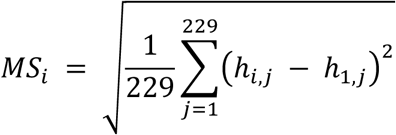

where *h* is plane-corrected middle-surface height. Acquisition 1 is zero by definition. To compare nominal sectioning thickness with final STEM tomography reconstruction thickness we calculated Z extent, which we defined by the number of sections in each final warped volume (412, 389, 395, 395 and 406, in acquisition order) multiplied by the corrected 1.5292 nm spacing. Percent deviation is 100 × (Z extent − 600 nm) / 600 nm. The reconstructed volumes were flattened with IMOD to compare reconstruction thickness. The best-matching upper and lower virtual Z slices were selected by visual inspection, and each flattened volume was trimmed to those boundaries for the comparison (Supplementary Fig. 2d).

### Computational workflow for STEM tomography reconstruction and restoration

To complement the high-throughput STEM tomography acquisition workflow, STEM tomography also requires a computational workflow that can turn thick-section tilt series into reproducible, analysis-ready volumes. In this work, we developed a reproducible computational pipeline for resin-embedded TEM/STEM tilt series. The aim of the pipeline was to convert microscope outputs and metadata into Warp-compatible inputs (Tegunov & Cramer, 2019), reconstruct full and noise-independent half tomograms, benchmark multiple deep-learning restoration strategies, and evaluate whether image restoration improved downstream visualization and segmentation of fine ultrastructural features.

### Tilt series preparation for Warp

Raw tilt series stacks and associated metadata files were first organized using a custom graphical user interface (GUI) (Github: nobias-fht/stem-tomography-gui). For each dataset, matching MRC and MDOC files were paired automatically by filename or, when naming was ambiguous, by an explicit comma-separated pairing file containing MRC, MDOC, and name columns. A dry-run mode was used before processing to verify the number of tilt images, the tilt-angle range, the output names, and the correspondence between each tilt stack and its metadata file.

After verification, tilt images were exported as individual TIFF files and the corresponding MDOC metadata were rewritten so that the *SubFramePath* entries pointed to the prepared image files. Slice ordering was set from the metadata z values for standard MRC/MDOC pairs, while tilt-ascending or tilt-descending ordering was reserved for datasets requiring manual reproduction of the original acquisition order. The conversion step generated a summary table, prepare_warp_summary.csv, recording the processed tilt series name, frame count, tilt range, and output MDOC path. This summary was used as the first quality control checkpoint before import into Warp.

### Warp preprocessing and tomogram reconstruction

Prepared TIFF tilt images and MDOC files were organized into a fixed project structure containing separate frames, MDOC, tomostar, warp_frame_series, and warp_tilt_series folders. Warp frame-series settings were generated with *WarpTools create_settings*, using dataset-specific pixel size, exposure, and image-extension parameters. These parameters were replaced by the calibrated acquisition values for each dataset.

Because the STEM datasets consisted of tilt images rather than movies requiring motion correction, Warp was used to export averaged micrographs and half averages from the frame-series representation using the command *WarpTools fs_export_micrographs*. Tilt series were then imported with *WarpTools ts_import* using the prepared MDOC files and exported frame series. Tilt series settings were generated from the resulting .tomostar files with dataset-specific pixel size, exposure, and tomogram dimensions.

Warp was used to generate tilt series stacks for downstream alignment using the command *WarpTools ts_stack*. Tilt series alignment was then performed in IMOD using the standard alignment workflow until the final aligned stack was accepted. The resulting alignment parameters were imported back into Warp with *WarpTools ts_import_alignments*, using the same pixel size as the aligned stack. Tomograms were reconstructed in Warp with *WarpTools ts_reconstruct*. Reconstructions were generated both as full tomograms and as even/odd half tomograms using the *--halfmap_tilts* option. The half tomograms were used as paired observations for self-supervised restoration and denoising, and were checked to confirm matching dimensions, pixel size, orientation, and contrast convention.

### Self-supervised restoration and denoising

We evaluated multiple restoration strategies using the full and even/odd half tomograms produced by the Warp reconstruction workflow. All restoration outputs were compared with the corresponding raw reconstruction to assess whether denoising improved interpretability without removing genuine high-frequency details or introducing artifacts. The same representative slices and regions of interest were used for visual comparison across methods.

#### cryoCARE

CryoCARE was used as a Noise2Noise-style denoising baseline. Training data were extracted from matched even and odd tomogram pairs using a JSON configuration listing the paired volumes in the same order. In the representative configuration, cubic training patches of 72 x 72 x 72 voxels were sampled, 1,200 slices were used for training-data generation, the train/validation split was set to 0.9, the tilt axis was set to Y, and 500 samples were used for normalization. The model was trained for 100 epochs with 200 steps per epoch, batch size 16, U-Net kernel size 3, U-Net depth 3, 16 initial feature channels, and learning rate 0.0004. Trained models were applied to the matched even/odd tomograms using tiled prediction when required by GPU memory.

#### Warp Noise2Map

Warp Noise2Map was evaluated as an integrated Warp-compatible denoising route. The even and odd reconstruction folders were supplied as the two observations, and the full reconstruction folder was supplied as the combined observation. In the representative run, spectrum flattening and augmentation were disabled, batch size was set to 4, and training was run for 10,000 iterations.

#### IsoNet2

IsoNet2 was evaluated as a missing-wedge-aware restoration workflow. STAR metadata were generated from the even and odd reconstruction folders and acquisition parameters, including pixel size, voltage, convergence/collection geometry as required by the software, and tilt range. Because HAADF-STEM produces incoherent mass-thickness contrast rather than phase-contrast CTF modulation, CTF- or phase-flipping-related options were not interpreted as physical HAADF-STEM corrections; when IsoNet2 required such fields, they were set to *False* and the output was evaluated primarily as a denoising and missing-wedge-restoration result.

#### ICECREAM

ICECREAM was used as a self-supervised restoration method incorporating equivariant regularization. Using the authors’ implementation, a four-level 3D U-Net was trained from scratch on cubic patches of 72 × 72 × 72 voxels sampled from the central region of the input tomograms. In the representative configuration, training comprised 50,000 iterations with a batch size of 8, a learning rate of 0.0001, an equivariant regularization weight of 2.0 and a dropout probability of 0.1. Restoration was performed using the latest saved model checkpoint, with an inference batch size of 5 and a patch stride of 36 voxels.

Restoration and denoising were run on our local cluster, on GPU nodes with a NVIDIA Tesla V100-SXM2-32GB GPU and 256 GB requested RAM. For each software package, we used the latest version available at the time of analysis: cryoCARE v0.3.0, Warp v2.0.0dev41 (including Noise2Map), IsoNet2 v2.0.0-beta and ICECREAM v0.4.

### Quality control and comparison of restored tomograms

Restoration quality was assessed by comparing unprocessed Warp reconstructions, restored outputs and independently reconstructed IMOD tomograms in spatially matched slices and regions of interest. Visual assessment focused on membrane continuity, vesicle boundaries, mitochondrial cristae, cytoskeletal filament visibility, background texture and edge sharpness. Potential restoration artifacts, including excessive smoothing, artificial texture, loss of small dense features and apparent connections, were examined against the unprocessed and half tomogram data. For figure preparation, a single linear intensity rescaling and offset were applied per output, followed by shared display limits without individual panel contrast adjustments.

Apparent contrast-to-noise ratio (CNR) (Mastronarde & Held, 2017; Welvaert & Rosseel, 2013), was measured in three matched 512 × 512-pixel regions containing a mitochondrion, a vesicular profile and neighboring membranes:

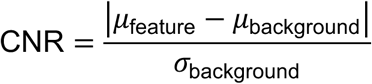

where μ denotes mean intensity and σ denotes the background intensity standard deviation. Feature and background masks were defined on the unprocessed Warp reconstruction after Gaussian filtering (σ = 3 pixels) and held fixed across outputs. Feature pixels were at or above the 90th intensity percentile; background pixels were within the 40th–60th intensity percentiles and the lowest 35% of gradient magnitudes. A six-pixel margin around features was excluded from the background, and a 12-pixel crop border was excluded from both masks. Filtering was used only to define masks; measurements used unsmoothed intensities. For IMOD, masks were mapped to native pixel coordinates to avoid intensity interpolation. Sensitivity to mask selection was assessed using 18 combinations per region, varying Gaussian widths (2, 3 and 4 pixels), feature thresholds (85th, 90th and 95th percentiles) and background intensity ranges (30th–70th or 40th–60th percentiles). CNR was termed *apparent* because background variation includes biological texture as well as noise.

### STEM tomogram segmentation analysis

IMOD reconstructed STEM tomograms were converted to 8-bit and segmented using Dragonfly 3D World version 2025.1 for 3D visualisation and analysis.

To test whether restoration improved biological analysis rather than only visual appearance, actin-rich regions and other fine ultrastructural features were segmented from selected tomograms. Ground truth from restored STEM tomograms was generated with local Otsu brush tool and a U-Net ++ (Zhou et al., 2020) was trained for classification and further 3D rendering and analysis.

### Analysis of actin architecture

Actin architecture was quantified using two complementary descriptors: projected directional order and planar actin-free clearance. Directional order measures whether local actin patterns share a common projected axis, whereas planar clearance measures the distribution of actin-free space in the imaging plane. Dragonfly 3D World was used for segmentation and measurements of these descriptors.

Projected axial order (R) describes how consistently the local actin aligns along the same axis when viewed in the XY projection. Each two-dimensional skeleton projection was divided into 50 × 50 pixel grid cells. In each cell, Dragonfly fitted an equivalent ellipse to the projected skeleton pattern. The ellipse’s long axis provided one local orientation, θᵢ. Thus, θᵢ describes the overall pattern in a grid cell rather than the orientation of every individual filament.

Grid cells with fewer than 50 skeleton voxels were excluded to avoid unreliable readout. The same grid, threshold and Z extent were used throughout. Cells containing more skeleton voxels received more weight, so well-supported orientations contributed more strongly to the result.

We considered actin axis at 0° equivalent to one at 180° as both describe the same line. Doubling each angle maps these equivalent axes onto the same circular direction before averaging. The voxel-weighted axial-order parameter was calculated as:

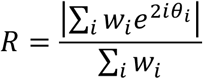

Here, *θᵢ* is the projected axis of cell *i*, *wᵢ* is the number of skeleton voxels in that cell, and the *i* inside the exponential is the imaginary unit. Conceptually, each local axis contributes to a weighted arrow. Similar axes reinforce one another; dispersed axes cancel one another. *R* is the length of the combined arrow divided by the total weight. *R* ranges from 0 to 1. A value near 1 means that most retained local patterns share a common projected axis. A value near 0 means that no single axis dominates (*R* is shown to two decimal points). The analysis was validated in microvilli, which present a stereotypical actin architecture (Supplementary Fig. 5–6).

Planar actin-free clearance describes the width of open spaces between actin structures in the XY plane. Identically sized windows were placed within each anatomical region using a fixed rule, while excluding exterior background, cell boundaries, and unrelated structures. For every non-actin pixel, a two-dimensional Euclidean distance map measured the shortest XY distance, *d*, to actin. Local clearance was:

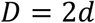

Multiplication by two converts the nearest-actin radius into a diameter-like clearance. The distance map used a skeleton of the segmented actin. For each tomogram, measurements from multiple predefined windows were summarized before comparison between biological replicates. The median planar actin-free clearance is used to describe the typical sampled clearance in nanometers.

## Data availability

The data supporting the findings of this study are available from the corresponding author upon reasonable request.

## Code availability

All code and documentation are accessible on Github (nobias-fht/stem-tomography-gui).

## Acknowledgments

We thank our colleagues from the Cryo-Electron Microscopy Unit at Human Technopole for scientific discussions and feedback. We thank Marco Besenzoni and Maura Francolini (University of Milan), Mewanthi Flaminia Kaluthantrige Don and Nereo Kalebic (Human Technopole), Roberto Marotta (Istituto Italiano di Tecnologia), Lidan Shi, Ilaria Raimondi and Marino Zerial (Human Technopole) and Giorgia Tanzi and Francesca Coscia (Human Technopole) for providing samples and specimens. We thank the Preclinical Research Facility of Human Technopole for supporting this study through animal tissue provision, collection, and processing. We also thank the ICT Team at Human Technopole for their technical support, particularly Daniele Colombo for scientific computing support.

## Author information

These authors contributed equally: Sihui Elisa Chen, Pedro Machado. Authors and Affiliations

## Human Technopole, Milan, Italy

Sihui Elisa Chen, Pedro Machado, Juan Manuel Battagliotti, Damian Dalle-Nogare, and Paolo Swuec.

## Contributions

S.C.E. and P.M.: conceptualization, methodology, investigation, formal analysis, validation, data curation, visualization, project administration, writing (original draft), writing (review and editing); J.M.B.: methodology, investigation, software, formal analysis, validation, writing (review and editing); P.S.: conceptualization, methodology, validation, resources, supervision, project administration, writing (review and editing).

Corresponding author Correspondence to Paolo Swuec.

## References

Antonica, F., Kasprzyk, D. F., Opitz, R., Iacovino, M., Liao, X. H., Dumitrescu, A. M., Refetoff, S., Peremans, K., Manto, M., Kyba, M., & Costagliola, S. (2012). Generation of functional thyroid from embryonic stem cells. Nature, 491(7422), 66–71. 10.1038/nature11525

Aoyama, K., Takagi, T., Hirase, A., & Miyazawa, A. (2008). STEM tomography for thick biological specimens. Ultramicroscopy, 109(1), 70–80. 10.1016/j.ultramic.2008.08.005

Belicova, L., Repnik, U., Delpierre, J., Gralinska, E., Seifert, S., Valenzuela, J. I., Morales-Navarrete, H. A., Franke, C., Räägel, H., Shcherbinina, E., Prikazchikova, T., Koteliansky, V., Vingron, M., Kalaidzidis, Y. L., Zatsepin, T., & Zerial, M. (2021). Anisotropic expansion of hepatocyte lumina enforced by apical bulkheads. Journal of Cell Biology, 220(10). 10.1083/jcb.202103003

Buchholz, T.-O., Jordan, M., Pigino, G., & Jug, F. (2019). Cryo-CARE: Content-Aware Image Restoration for Cryo-Transmission Electron Microscopy Data. 2019 IEEE 16th International Symposium on Biomedical Imaging (ISBI 2019), 502–506. 10.1109/ISBI.2019.8759519

Buchholz, T.-O., Krull, A., Shahidi, R., Pigino, G., Jékely, G., & Jug, F. (2019). Content-aware image restoration for electron microscopy. In Methods in Cell Biology (Vol. 152, pp. 277–289). 10.1016/bs.mcb.2019.05.001

Buerger, K., Schmidt, K. N., Fokkema, J., Gerritsen, H. C., Maier, O., de Vries, U., Zaytseva, Y., Rachel, R., & Witzgall, R. (2021). On-section correlative light and electron microscopy of large cellular volumes using STEM tomography. In Methods in Cell Biology (1st ed., Vol. 162). Elsevier Inc. 10.1016/bs.mcb.2020.09.002

Colombo, M. N., Maiellano, G., Putignano, S., Scandella, L., & Francolini, M. (2021). Comparative 2D and 3D ultrastructural analyses of dendritic spines from CA1 pyramidal neurons in the mouse hippocampus. International Journal of Molecular Sciences, 22(3), 1–16. 10.3390/ijms22031188

Cserép, C., Pósfai, B., Schwarcz, A. D., & Dénes, Á. (2018). Mitochondrial ultrastructure is coupled to synaptic performance at axonal release sites. eNeuro, 5(1). 10.1523/ENEURO.0390-17.2018

Deerinck, T., Bushong, E., Lev-Ram, V., Shu, X., Tsien, R., & Ellisman, M. (2010). Enhancing Serial Block-Face Scanning Electron Microscopy to Enable High Resolution 3-D Nanohistology of Cells and Tissues. Microscopy and Microanalysis, 16(S2), 1138–1139. 10.1017/s1431927610055170

Denk, W., & Horstmann, H. (2004). Serial block-face scanning electron microscopy to reconstruct three-dimensional tissue nanostructure. PLoS Biology, 2(11). 10.1371/journal.pbio.0020329

Don, F. K., Barelli, C., Bonfanti, M., Passi, M., Bosotti, R., Wagner, L., Capra, E., Bertani, I., Ricca, D., Casagrande, F., Fasciani, A., Peano, C., & Kalebic, N. (2026). Human basal radial glia morphotypes are transcriptionally distinct and exhibit different cell fate determination. 10.64898/2026.01.22.701090

Egerton, R. F., Hayashida, M., & Malac, M. (2023). Transmission electron microscopy of thick polymer and biological specimens. Micron, 169(March), 103449. 10.1016/j.micron.2023.103449

Heinz, V., Rachel, R., & Ziegler, C. (2025). Application of STEM tomography to investigate smooth ER morphology under stress conditions. Journal of Microscopy, 299(3), 228–241. 10.1111/jmi.70020

Hohmann-Marriott, M. F., Sousa, A. A., Azari, A. A., Glushakova, S., Zhang, G., Zimmerberg, J., & Leapman, R. D. (2009). Nanoscale 3D cellular imaging by axial scanning transmission electron tomography. Nature Methods, 6(10), 729–731. 10.1038/nmeth.1367

Hua, Y., Laserstein, P., & Helmstaedter, M. (2015). Large-volume en-bloc staining for electron microscopy-based connectomics. Nature Communications, 6. 10.1038/ncomms8923

Kim, E., Lee, J., Noh, S., Kwon, O., & Mun, J. Y. (2020). Double staining method for array tomography using scanning electron microscopy. Applied Microscopy, 50(1). 10.1186/s42649-020-00033-8

Kirschning, E., Rutter, G., & Hohenberg, H. (1998). High-pressure freezing and freeze-substitution of native rat brain: Suitability for preservation and immunoelectron microscopic localization of myelin glycolipids. Journal of Neuroscience Research, 53(4), 465–474. 10.1002/(SICI)1097-4547(19980815)53:4<465::AID-JNR8>3.0.CO;2-4

Kishore, V., Debarnot, V., Righetto, R. D., Engel, B. D., & Dokmanić, I. (2026). ICECREAM: high-fidelity equivariant cryo-electron tomography. Acta Crystallographica Section D: Structural Biology, 82, 295–313. 10.1107/S2059798326001622

Kuipers, J., Kalicharan, R. D., Wolters, A. H. G., van Ham, T. J., & Giepmans, B. N. G. (2016). Large-scale scanning transmission electron microscopy (nanotomy) of healthy and injured zebrafish brain. Journal of Visualized Experiments, 2016(111), 12–14. 10.3791/53635

Lehtinen, J., Munkberg, J., Hasselgren, J., Laine, S., Karras, T., Aittala, M., & Aila, T. (2018). Noise2Noise: Learning Image Restoration without Clean Data. Proceedings of the 35th International Conference on Machine Learning, 80, 2965–2974. https://proceedings.mlr.press/v80/lehtinen18a.html

Liu, Y.-T., Fan, H., Jih, J., Tran, L., Zhang, X., & Zhou, Z. H. (2025). IsoNet2 determines cellular structures at submolecular resolution without averaging. bioRxiv. 10.64898/2025.12.09.693325

Loomba, S., Mennella, V., & Bleck, C. K. E. (2026). Volume electron microscopy at an inflection point: challenges and opportunities ahead. Methods in Microscopy. 10.1515/mim-2026-0011

Maiellano, G., Scandella, L., & Francolini, M. (2023). Exploiting volume electron microscopy to investigate structural plasticity and stability of the postsynaptic compartment of central synapses. In Frontiers in Cellular Neuroscience (Vol. 17). Frontiers Media S.A. 10.3389/fncel.2023.1153593

Mastronarde, D. N. (2005). Automated electron microscope tomography using robust prediction of specimen movements. Journal of Structural Biology, 152(1), 36–51. 10.1016/j.jsb.2005.07.007

Mastronarde, D. N. (2008). Correction for non-perpendicularity of beam and tilt axis in tomographic reconstructions with the IMOD package. Journal of Microscopy, 230(2), 212–217. 10.1111/j.1365-2818.2008.01977.x

Mastronarde, D. N., & Held, S. R. (2017). Automated tilt series alignment and tomographic reconstruction in IMOD. Journal of Structural Biology, 197(2), 102–113. 10.1016/j.jsb.2016.07.011

Micheva, K. D., & Smith, S. J. (2007). Array Tomography: A New Tool for Imaging the Molecular Architecture and Ultrastructure of Neural Circuits. Neuron, 55(1), 25–36. 10.1016/j.neuron.2007.06.014

Mironov, A. A., Sesorova, I. S., Vavilov, P. S., Longoni, R., Briata, P., Gherzi, R., & Beznoussenko, G. V. (2025). Structure of the Secretory Compartments in Goblet Cells in the Colon and Small Intestine. Cells, 14(15), 1185. 10.3390/cells14151185

Peddie, C. J., & Collinson, L. M. (2014). Exploring the third dimension: Volume electron microscopy comes of age. In Micron (Vol. 61, pp. 9–19). Elsevier Ltd. 10.1016/j.micron.2014.01.009

Peddie, C. J., Genoud, C., Kreshuk, A., Meechan, K., Micheva, K. D., Narayan, K., Pape, C., Parton, R. G., Schieber, N. L., Schwab, Y., Titze, B., Verkade, P., Weigel, A., & Collinson, L. M. (2022a). Volume electron microscopy. Nature Reviews Methods Primers, 2(1). 10.1038/s43586-022-00131-9

Phan, S., Terada, M., & Lawrence, A. (2009). Serial reconstruction and montaging from large-field electron microscope tomograms. Proceedings of the 31st Annual International Conference of the IEEE Engineering in Medicine and Biology Society: Engineering the Future of Biomedicine, EMBC 2009, 5772–5776. 10.1109/IEMBS.2009.5332531

Rachel, R., Walther, P., Maaßen, C., Daberkow, I., Matsuoka, M., & Witzgall, R. (2020). Dual-axis STEM tomography at 200 kV: Setup, performance, limitations. Journal of Structural Biology, 211(3), 107551. 10.1016/j.jsb.2020.107551

Radulović, S., Sunkara, S., Rachel, R., & Leitinger, G. (2022). Three-dimensional SEM, TEM, and STEM for analysis of large-scale biological systems. In Histochemistry and Cell Biology (Vol. 158, Number 3, pp. 203–211). Springer Science and Business Media Deutschland GmbH. 10.1007/s00418-022-02117-w

Sousa, A. A., Azari, A. A., Zhang, G., & Leapman, R. D. (2011). Dual-axis electron tomography of biological specimens: Extending the limits of specimen thickness with bright-field STEM imaging. Journal of Structural Biology, 174(1), 107–114. 10.1016/j.jsb.2010.10.017

Tegunov, D., & Cramer, P. (2019). Real-time cryo-electron microscopy data preprocessing with Warp. Nature Methods, 16, 1146–1152. 10.1038/s41592-019-0580-y

Tegunov, D., Xue, L., Dienemann, C., Cramer, P., & Mahamid, J. (2021). Multi-particle cryo-EM refinement with M visualizes ribosome-antibiotic complex at 3.5 Å in cells. Nature Methods, 18, 186–193. 10.1038/s41592-020-01054-7

Welvaert, M., & Rosseel, Y. (2013). On the definition of signal-to-noise ratio and contrast-to-noise ratio for fMRI data. PLoS ONE, 8(11). 10.1371/journal.pone.0077089

Xu, C. S., Hayworth, K. J., Lu, Z., Grob, P., Hassan, A. M., García-Cerdán, J. G., Niyogi, K. K., Nogales, E., Weinberg, R. J., & Hess, H. F. (2017). Enhanced FIB-SEM systems for large-volume 3D imaging. eLife, 6, 1–36. 10.7554/eLife.25916

Yakushevska, A. E., Lebbink, M. N., Geerts, W. J. C., Spek, L., van Donselaar, E. G., Jansen, K. A., Humbel, B. M., Post, J. A., Verkleij, A. J., & Koster, A. J. (2007). STEM tomography in cell biology. Journal of Structural Biology, 159(3), 381–391. 10.1016/j.jsb.2007.04.006

Zhou, Z., Siddiquee, M. M. R., Tajbakhsh, N., & Liang, J. (2020). UNet++: Redesigning Skip Connections to Exploit Multiscale Features in Image Segmentation. http://arxiv.org/abs/1912.05074

