## Supplementary Data for "High-throughput STEM Tomography for Targeted Multiscale Volume Imaging"

**Supplementary Table 1 | STEM tomography data acquisition duration across different volumes and sample ranges.** Data compiled and calculated from *mdoc* metadata files corresponding to STEM tilt series acquired with either TFS Tomography or SerialEM. Tilt series were all acquired at 1.5°tilt increment, 4096x4096 frame and 0.5 µs dwell time: variations in duration due to focus and tracking variations in the acquisition strategy.

| Specimen ID | ROI ID | Sampling (nm) | Duration | Volume ($µm^3$) |
| --- | --- | --- | --- | --- |
| **OTO-org** | Pos1 | 8.5 | 0:21:22 | 1197.2 |
| **OTO-org** | Pos2 | 8.5 | 0:21:35 | 1197.2 |
| **OTO-org** | Pos3 | 8.5 | 0:21:38 | 1197.2 |
| **OTO-org** | Pos4 | 8.5 | 0:22:10 | 1197.2 |
| **OTO-org** | Pos5 | 8.5 | 0:21:30 | 1197.2 |
| **Brain-tiss** | Pos1 | 8.5 | 0:21:42 | 718.3 |
| **Brain-tiss** | Pos2 | 8.5 | 0:21:44 | 718.3 |
| **Brain-tiss** | Pos3 | 8.5 | 0:21:48 | 718.3 |
| **Brain-tiss** | Pos4 | 8.5 | 0:21:47 | 718.3 |
| **Brain-tiss** | Pos5 | 8.5 | 0:21:48 | 718.3 |
| **Brain-tiss** | pos2 | 4.0 | 0:26:22 | 299.3 |
| **Brain-tiss** | pos3 | 4.0 | 0:26:21 | 299.3 |
| **Brain-tiss** | pos4 | 4.0 | 0:26:19 | 299.3 |
| **Brain-tiss** | pos5 | 4.0 | 0:26:23 | 299.3 |
| **Brain-tiss** | pos6 | 4.0 | 0:26:21 | 299.3 |
| **Brain-tiss** | Pos1 | 3.0 | 0:26:11 | 90.8 |
| **Brain-tiss** | Pos2 | 3.0 | 0:26:12 | 90.8 |
| **Brain-tiss** | Pos3 | 3.0 | 0:26:09 | 90.8 |
| **Brain-tiss** | Pos4 | 3.0 | 0:26:12 | 90.8 |
| **Brain-tiss** | Pos5 | 3,0 | 0:26:12 | 90.8 |
| **Brain-tiss** | pos2 | 2.0 | 0:29:12 | 75.7 |
| **Brain-tiss** | pos3 | 2.0 | 0:25:55 | 75.7 |
| **Brain-tiss** | pos4 | 2.0 | 0:25:55 | 75.7 |
| **Brain-tiss** | pos5 | 2.0 | 0:25:55 | 75.7 |
| **Brain-tiss** | pos6 | 2.0 | 0:25:55 | 75.7 |

| | | | | |
| --- | --- | --- | --- | --- |
| **Dros-tiss** | pos11 | 1.5 | 0:25:21 | 22.3 |
| **Dros-tiss** | pos10 | 1.5 | 0:25:21 | 22.3 |
| **Dros-tiss** | pos9 | 1.5 | 0:25:17 | 22.3 |
| **Dros-tiss** | pos8 | 1.5 | 0:25:21 | 22.3 |
| **Dros-tiss** | pos7 | 1.5 | 0:25:17 | 22.3 |
| **Hepato-cell** | Pos1 | 0.7 | 0:35:03 | 5.4 |
| **Hepato-cell** | pos2 | 0.7 | 0:32:42 | 5.4 |
| **Hepato-cell** | pos3 | 0.7 | 0:32:57 | 5.4 |
| **Hepato-cell** | pos4 | 0.7 | 0:35:05 | 5.4 |
| **Hepato-cell** | pos5 | 0.7 | 0:36:08 | 5.4 |
| **Mean ± s.d.** | | | **0:26:02 ± 0:04:03** | |

**a** Individual reconstructions

| Filename | Nominal (nm) | Pixel Z (nm) | Z size (voxels) | Reconstruction Z (nm) | Reconstruction / nominal (%) |
| --- | --- | --- | --- | --- | --- |
| 200nm_12um_ts2_rec.mrc | 200 | 2.999 | 60 | 179.94 | 89.97 |
| 200nm_12um_ts3_rec.mrc | 200 | 2.999 | 74 | 221.93 | 110.96 |
| 200nm_12um_ts1_rec.mrc | 200 | 2.999 | 81 | 242.92 | 121.46 |
| ts2_rec.mrc | 200 | 1.535 | 114 | 174.99 | 87.49 |
| ts3_rec.mrc | 200 | 1.535 | 109 | 167.31 | 83.66 |
| ts4_flat_rec.mrc | 200 | 1.535 | 150 | 230.25 | 115.13 |
| ts4_rec.mrc | 200 | 1.535 | 101 | 155.03 | 77.52 |
| **Mean — 200 nm (n=7)** | **200** | **—** | **—** | **196.05 ± 34.75** | **98.03 ± 17.38** |
| 1.5nm_pos1_HAADF_rec.mrc | 600 | 1.482 | 424 | 628.37 | 104.73 |
| 1.5nm_pos11_HAADF_rec.mrc | 600 | 1.482 | 412 | 610.58 | 101.76 |
| 1.5nm_pos2_HAADF_rec.mrc | 600 | 1.482 | 434 | 643.19 | 107.20 |
| 1.5nm_pos4_HAADF_rec.mrc | 600 | 1.482 | 384 | 569.09 | 94.85 |
| 1.5nm_pos7_HAADF_rec.mrc | 600 | 1.482 | 393 | 582.43 | 97.07 |
| 1p5nm_pos9_HAADF_rec.mrc | 600 | 1.482 | 435 | 644.67 | 107.44 |
| **Mean — 600 nm (n=6)** | **600** | **—** | **—** | **613.05 ± 31.68** | **102.18 ± 5.28** |
| Position_1_HAADF_rec.mrc | 800 | 8.451 | 92 | 777.49 | 97.19 |
| Position_2_HAADF_rec.mrc | 800 | 8.451 | 108 | 912.71 | 114.09 |
| Position_3_HAADF_rec.mrc | 800 | 8.451 | 118 | 997.22 | 124.65 |
| Position_4_2k_1us_HAADF_rec.mrc | 800 | 8.451 | 90 | 760.59 | 95.07 |
| Position_4_2k_1us_noauto_HAADF_rec.mrc | 800 | 8.451 | 90 | 760.59 | 95.07 |
| Position_4_2k_500ns_1_HAADF_rec.mrc | 800 | 8.451 | 99 | 836.65 | 104.58 |
| **Mean — 800 nm (n=6)** | **800** | **—** | **—** | **840.87 ± 96.47** | **105.11 ± 12.06** |
| 2nm_pos2_HAADF_rec.mrc | 1000 | 2.113 | 434 | 917.04 | 91.70 |
| 2nm_pos3_HAADF_rec.mrc | 1000 | 2.113 | 471 | 995.22 | 99.52 |
| 2nm_pos3_deconv05_3_5_rec.mrc | 1000 | 2.113 | 417 | 881.12 | 88.11 |
| 2nm_pos3_deconv_rec.mrc | 1000 | 2.113 | 417 | 881.12 | 88.11 |
| 2nm_pos4_HAADF_rec.mrc | 1000 | 2.113 | 443 | 936.06 | 93.61 |
| 2nm_pos5_HAADF_rec.mrc | 1000 | 2.113 | 415 | 876.89 | 87.69 |
| 2nm_pos6_HAADF_rec.mrc | 1000 | 2.113 | 431 | 910.70 | 91.07 |
| 4nm_pos2_HAADF_rec.mrc | 1000 | 4.226 | 243 | 1026.92 | 102.69 |
| 4nm_pos3_HAADF_rec.mrc | 1000 | 4.226 | 231 | 976.21 | 97.62 |
| 4nm_pos4_HAADF_rec.mrc | 1000 | 4.226 | 276 | 1166.38 | 116.64 |
| 4nm_pos5_HAADF_rec.mrc | 1000 | 4.226 | 252 | 1064.95 | 106.50 |
| 4nm_pos6_HAADF_rec.mrc | 1000 | 4.226 | 246 | 1039.60 | 103.96 |
| 8nm_pos2_bis__HAADF_rec.mrc | 1000 | 8.451 | 142 | 1200.04 | 120.00 |
| 8nm_pos3_bis___HAADF_rec.mrc | 1000 | 8.451 | 139 | 1174.69 | 117.47 |
| 8nm_pos4_bis__HAADF_rec.mrc | 1000 | 8.451 | 143 | 1208.49 | 120.85 |
| 8nm_pos5_bis__HAADF_rec.mrc | 1000 | 8.451 | 134 | 1132.43 | 113.24 |
| 8nm_pos6_bis__HAADF_rec.mrc | 1000 | 8.451 | 164 | 1385.96 | 138.60 |
| 8nm_pos7_HAADF_rec.mrc | 1000 | 8.451 | 128 | 1081.73 | 108.17 |
| 8nm_pos8_HAADF_rec.mrc | 1000 | 8.451 | 144 | 1216.94 | 121.69 |
| **Mean — 1000 nm (n=19)** | **1000** | **—** | **—** | **1056.45 ± 143.54** | **105.64 ± 14.35** |

| 75% | 80% | 85% | 90% | 95% | 100% | 105% | 110% | 115% | 120% | 125% | 130% | 135% | 140% |
| --- | --- | --- | --- | --- | --- | --- | --- | --- | --- | --- | --- | --- | --- |
| Below nominal | | | | | Matches nominal | | | | | | | | Above nominal |

**b** Nominal and average thickness

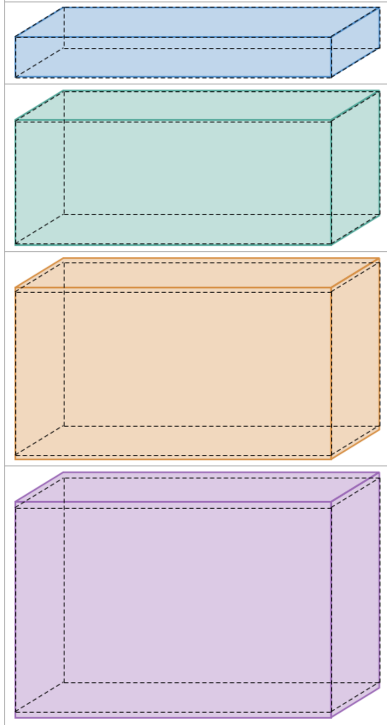

| Reconstruction/nominal thickness (schematic representation) | Nominal thickness (nm) | Average thickness (nm) |
| --- | --- | --- |
| | **200** | **196.1** |
| | **600** | **613.1** |
| | **800** | **840.9** |
| | **1000** | **1056.4** |

**Supplementary Fig. 1 | Comparison of the nominal section thickness with the reconstruction Z dimension of the STEM tomograms. a,** table of individual reconstructions. The nominal thickness set at the microtome was used as the reference. Reconstructed *z*-thicknesses were calculated by multiplying the tomogram *z*-size (slices number) by the pixel size. The nominal-to-reconstructed *z* ratio (%) was calculated for each acquisition. Values of 100% are shown in white; values below 100% in increasingly dark blue, and values above 100% on an orange scale. **b,** Schematic representation of the data reported in **a**. each mean nominal section thickness is represented by a dashed black parallelepiped. Parallelepipeds represent the mean reconstructed thickness for each nominal thickness: 200 nm (blue), 600 nm (teal), 800 nm (orange), and 1000 nm (purple).

**Supplementary Table 2 | Summary of the different preparation workflows and sample types.** Samples were selected to cover the range from single cells to organoids and tissues, as well as including the most common preparation workflows for vEM.

| Sample type | Sample ID | Preservation or fixation | Staining | Processing | Resin |
| --- | --- | --- | --- | --- | --- |
| **Mouse primary hepatocytes** | Hepato-cell | High pressure freezing | 0.10% Uranyl Acetate 0.01% glutaraldehyde, and 1.00% water in acetone; post staining in Reynold’s lead citrate | Freeze substitution | HM20 |
| **Mouse thyroid organoid** | Thyr-org | High pressure freezing | 0.1% Uranyl Acetate | Freeze substitution | HM20 |
| **Mouse brain organoid** | Brain-org | 2.5% Paraformaldeyde, 2.5% Glutaraldehyde in 0.1M Cacodylate buffer | rOTO | Room-temperature processing | EPON |
| **Drosophila brain tissue** | Dros-tiss | High pressure freezing | 2%$OsO4$+0.4% uranyl acetate in acetone | Freeze substitution | EPON |
| **HEK cell line** | HEK-cell | High pressure freezing | 2%$OsO4$+0.4% uranyl acetate in acetone | Freeze substitution | EPON |
| **Mouse brain tissue** | Brain-tiss | 2% Paraformaldehyde, 2.5% Glutaraldehyde in 0.1M Cacodylate buffer | Osmium,<br>20% Uranyl acetate in EtOH | Room-temperature processing | EPON/Spurr |

**Supplementary Table 3 | Nominal sampling, XY FOV and calculated nominal volume coverage for meso-volume STEM tomography.** Volumes were calculated as XY FOV × nominal z extent, using z = 200 - 1,000 nm. Values represent nominal geometric coverage and do not necessarily indicate the reconstructed z extent of every dataset.

| Nominal sampling (nm) | Nominal x,y FOV (µm × µm) | Calculated nominal volume range ($µm^3$; z = 0.2–1.0 µm) |
| --- | --- | --- |
| **12.0** | 49.0 × 49.0 | 480.2-2,401.0 |
| **8.5** | 34.6 × 34.6 | 239.4–1,197.2 |
| **6.0** | 24.5 × 24.5 | 120.1–600.3 |
| **4.0** | 17.3 × 17.3 | 59.9–299.3 |
| **3.0** | 12.2 × 12.2 | 29.8–148.8 |
| **2.0** | 8.7 × 8.7 | 15.1–75.7 |
| **1.5** | 6.1 × 6.1 | 7.4–37.2 |
| **1.0** | 4.3 × 4.3 | 3.7–18.5 |
| **0.7** | 3.0 × 3.0 | 1.8–9.0 |

**Supplementary Table 4 | Comparison of Aquilos 2 automated slice-and-view FIB–SEM and STEM tomography.** Both datasets were obtained from the same brain-organoid sample. Projected area was calculated from the lateral field of view, reconstructed volume as projected area × sampled depth and volume throughput as reconstructed volume divided by acquisition time. Nominal voxel sampling denotes the reconstruction sampling interval and should not be interpreted as a direct measurement of spatial resolution.

| Parameter | FIB–SEM | STEM tomography |
| --- | ---: | ---: |
| **Sample** | Same brain-organoid sample | Same brain-organoid sample |
| **Field of view** | 23.12 × 15.07 µm | 34.6 × 34.6 µm |
| **Projected area** | 348.4 $µm^2$ | 1,197.2 $µm^2$ |
| **Sampled depth** | 4.0 µm | 1.0 µm |
| **Reconstructed volume** | 1,393.7 $µm^3$ | 1,197.2 $µm^3$ |
| **Nominal voxel sampling** | 10 nm isotropic | 8.5 nm |
| **Acquisition time** | 13 h 38 min | 21 min |
| **Volume throughput** | 1.70 $µm^3$ $min^{-1}$ | ≥39.9 $µm^3$ $min^{-1}$ |
| **Acquisition principle** | 400 destructive milling/imaging cycles | Tilt series acquisition without material removal |

**Supplementary Table 5 |** Published Janelia FIB–SEM datasets used for descriptive operating-context comparison. Dataset identifiers, source URLs, voxel sampling, reconstructed volumes and reported imaging durations are shown. Volume throughput was calculated as reconstructed volume divided by imaging duration after conversion of reported days to hours (1 day = 24 h). These datasets are included for descriptive comparison only; differences in specimen, preparation, instrumentation and acquisition settings preclude direct statistical comparison.

| Dataset ID | Source | Sampling x, y, z (nm) | Volume ($\mu m^3$) | Imaging duration (days) | Throughput ($\mu m^3\ h^{-1}$) |
| --- | --- | --- | --- | --- | --- |
| **jrc_mus-liver** | openorganelle.janelia.org/datasets/jrc_mus-liver | 8.0, 8.0, 8.0 | 742,427.4 | 8 | 3,866.8 |
| **jrc_macrophage-2** | openorganelle.janelia.org/datasets/jrc_macrophage-2 | 4.0, 4.0, 3.4 | 11,840.0 | 20 | 24.7 |
| **jrc_mus-nacc-2** | openorganelle.janelia.org/datasets/jrc_mus-nacc-2 | 4.0, 4.0, 2.3 | 174.7 | 1 | 7.3 |
| **aic_desmosome-3** | openorganelle.janelia.org/datasets/aic_desmosome-3 | 4.0, 4.0, 4.0 | 146.2 | 8 | 0.8 |
| **jrc_mus-heart-1** | openorganelle.janelia.org/datasets/jrc_mus-heart-1 | 8.0, 8.0, 8.0 | 3,364,236.0 | 23 | 6,094.6 |
| **jrc_mus-kidney-3** | openorganelle.janelia.org/datasets/jrc_mus-kidney-3 | 8.0, 8.0, 8.0 | 2,823,689.0 | 36 | 3,268.2 |

.

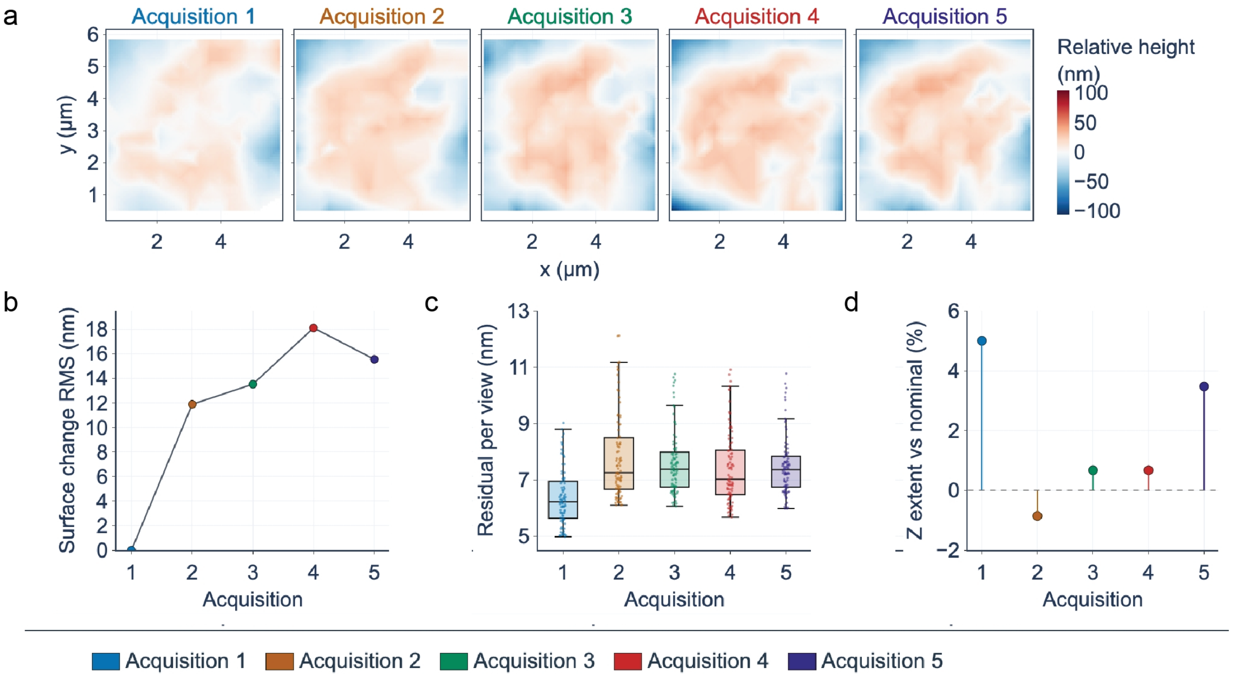


**Supplementary Fig. 2 | Repeated STEM tilt series acquisition in the same FOV causes negligible section warping and thinning.** **a,** Surface-shape maps of the same reconstructed field after each acquisition. The color shows height relative to the middle plane: white is 0 nm, blue is below, and red is above. **b,** Root-mean-square (RMS) change in middle-surface height relative to acquisition 1. Colours illustrate the measured change *between* maps. **c,** Distributions of per-view alignment residuals from the *tiltalign* logs (89 views per acquisition) after the first *compute alignment* in IMOD. Boxes summarize the per-view values; dots show individual views. The y is displayed from 4.5 to 13 nm. **d,** Reconstructed volume Z extent relative to the nominal 600 nm section thickness. (blue – acquisition 1, orange – acquisition 2, green – acquisition 3, red – acquisition. 4, purple – acquisition 5).

**Supplementary Table 6 |** Apparent CNR in the three matched crops. Comparison of cryoCARE, Warp Noise2Map, IsoNet2 and ICECREAM with unprocessed Warp and conventional IMOD in three matched regions of STEM tomogram: a mitochondrion, a vesicular profile and neighboring membranes. The crop locations and corresponding images are shown in Supplementary Figs. 3 and 4. All four restoration outputs increased apparent contrast-to-noise ratio (CNR) relative to the unprocessed Warp, by 1.65–6.42-fold across the three regions. cryoCARE, IsoNet2 and ICECREAM also had higher CNR than IMOD in each region; Noise2Map values overlapped those of IMOD. Overall, these measurements show that restoration makes feature-rich regions easier to distinguish from the surrounding background in the examined dataset. Each value describes one crop from the same tomogram. The three crops are not independent biological replicates. A higher value corresponds with a better visualization of a feature in comparison with the background.

| Processing route | Mitochondrion | Vesicular profile | Membrane boundaries |
| --- | --- | --- | --- |
| **Conventional IMOD** | 1.27 | 1.62 | 1.91 |
| **Unprocessed Warp** | 0.87 | 0.96 | 0.95 |
| **Warp + cryoCARE** | 5.08 | 6.14 | 5.86 |
| **Warp + Noise2Map** | 1.43 | 1.67 | 1.60 |
| **Warp + IsoNet2** | 4.34 | 5.38 | 4.88 |
| **Warp + ICECREAM** | 3.56 | 4.30 | 3.72 |

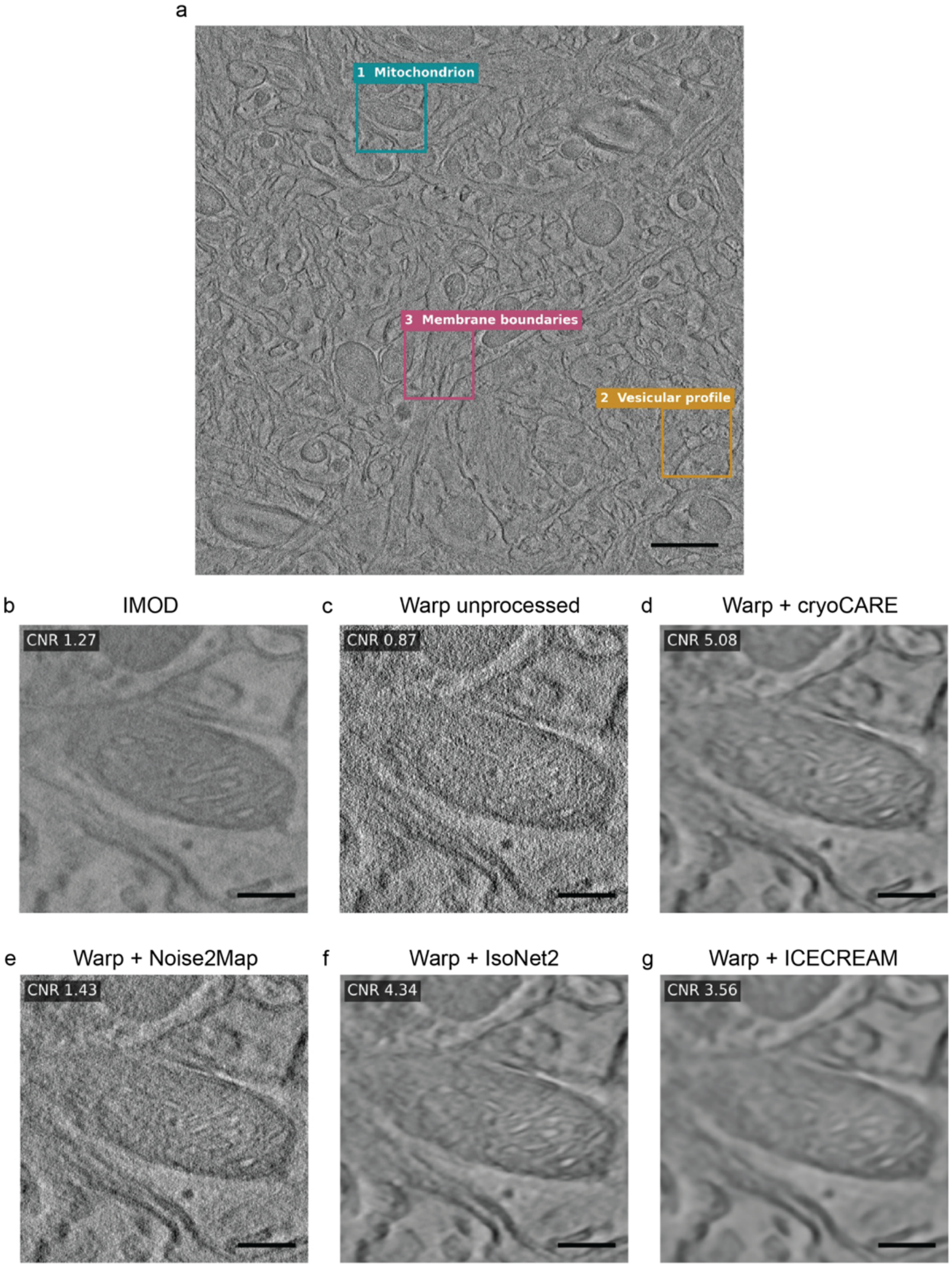


**Supplementary Fig. 3 |** Crop locations and mitochondrial comparison. **a,** full XY section of unprocessed Warp slice. Boxes mark the mitochondrial (1), vesicular (2) and membrane (3) crops. The centered mitochondrial crop across all six processing routes with apparent CNR indicated in each panel: **b,** IMOD reconstruction; **c,** unprocessed Warp; **d,** cryoCARE; **e,** Noise2Map; **f,** IsoNet2; **g,** and ICECREAM. The same registered region and display window were used across outputs. Scale bars, 1000 nm (full section), and 200 nm (crops).

### Vesicular profile

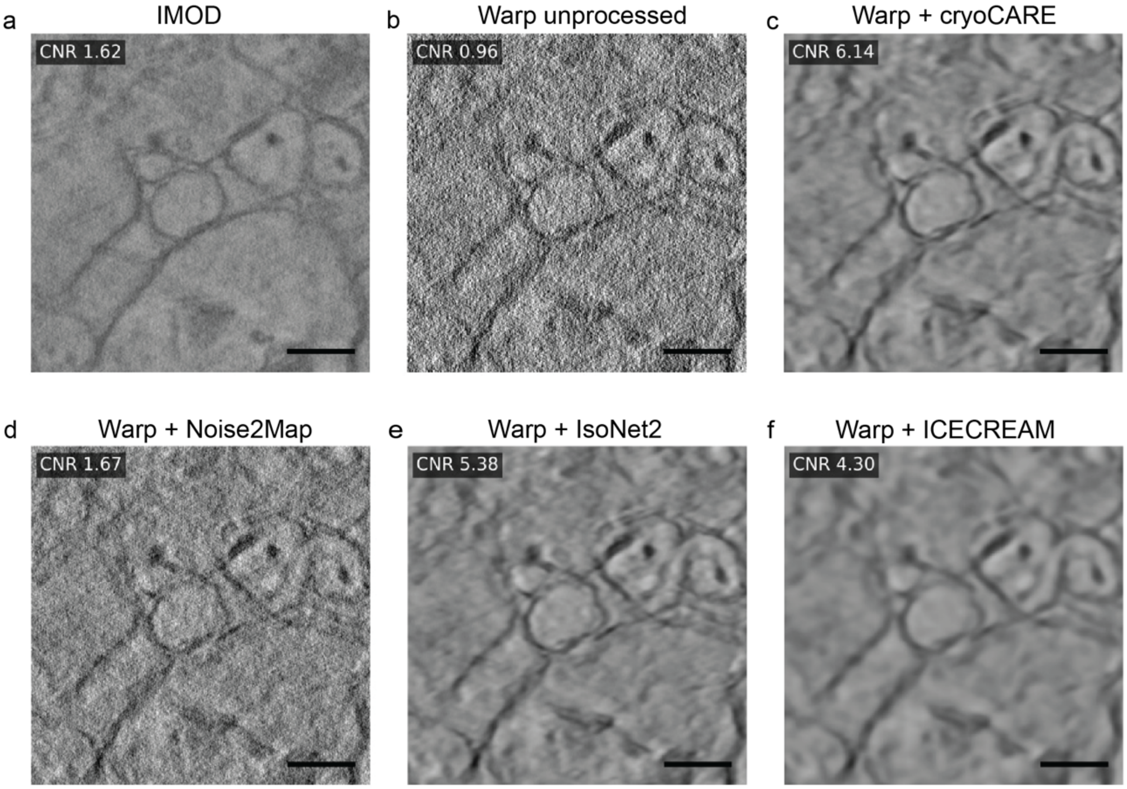


### Membrane profile

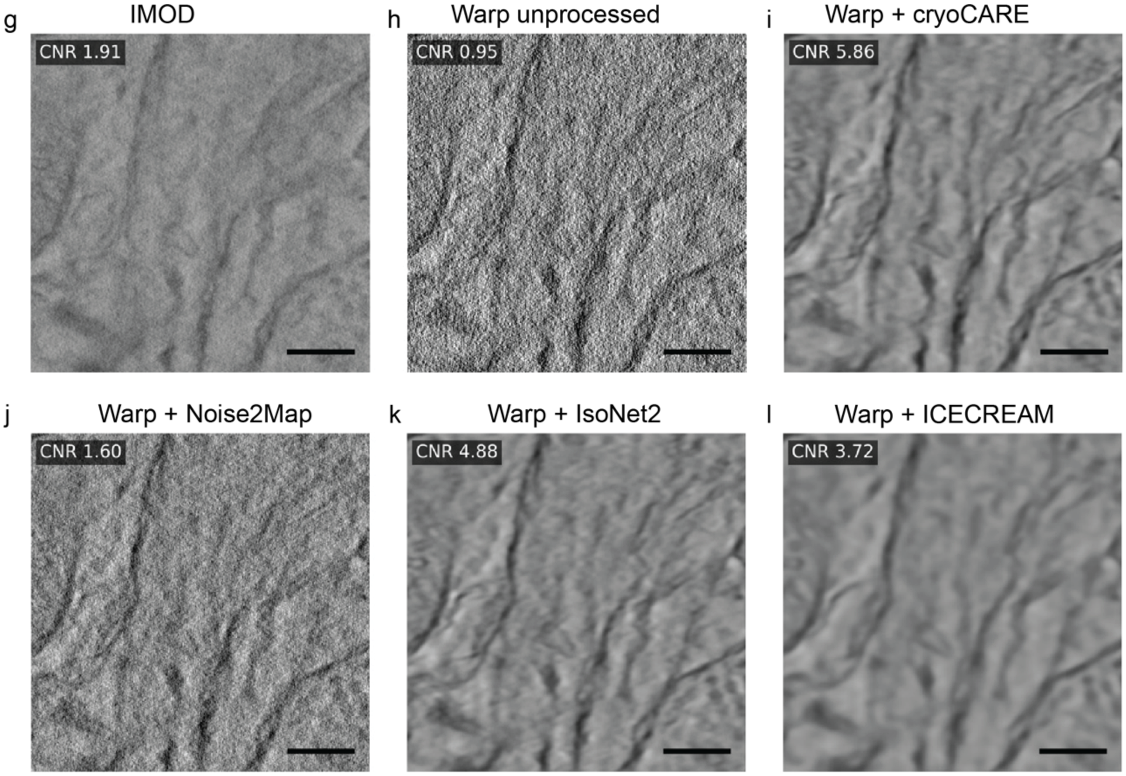


888

**Supplementary Fig. 4 |** Vesicular and membrane comparisons. Matched crops from regions 2 and 3 in Supplementary Fig. 3, respectively. Each group shows **a and g,** IMOD reconstruction; **b and h,** unprocessed Warp; **c and i,** cryoCARE; **d and j,** Warp Noise2Map; **e and k,** IsoNet2; **f and l,** ICECREAM, respectively. Apparent CNR is indicated in each panel. All panels share the display window used in Supplementary Fig. 3. Scale bars, 200 nm.

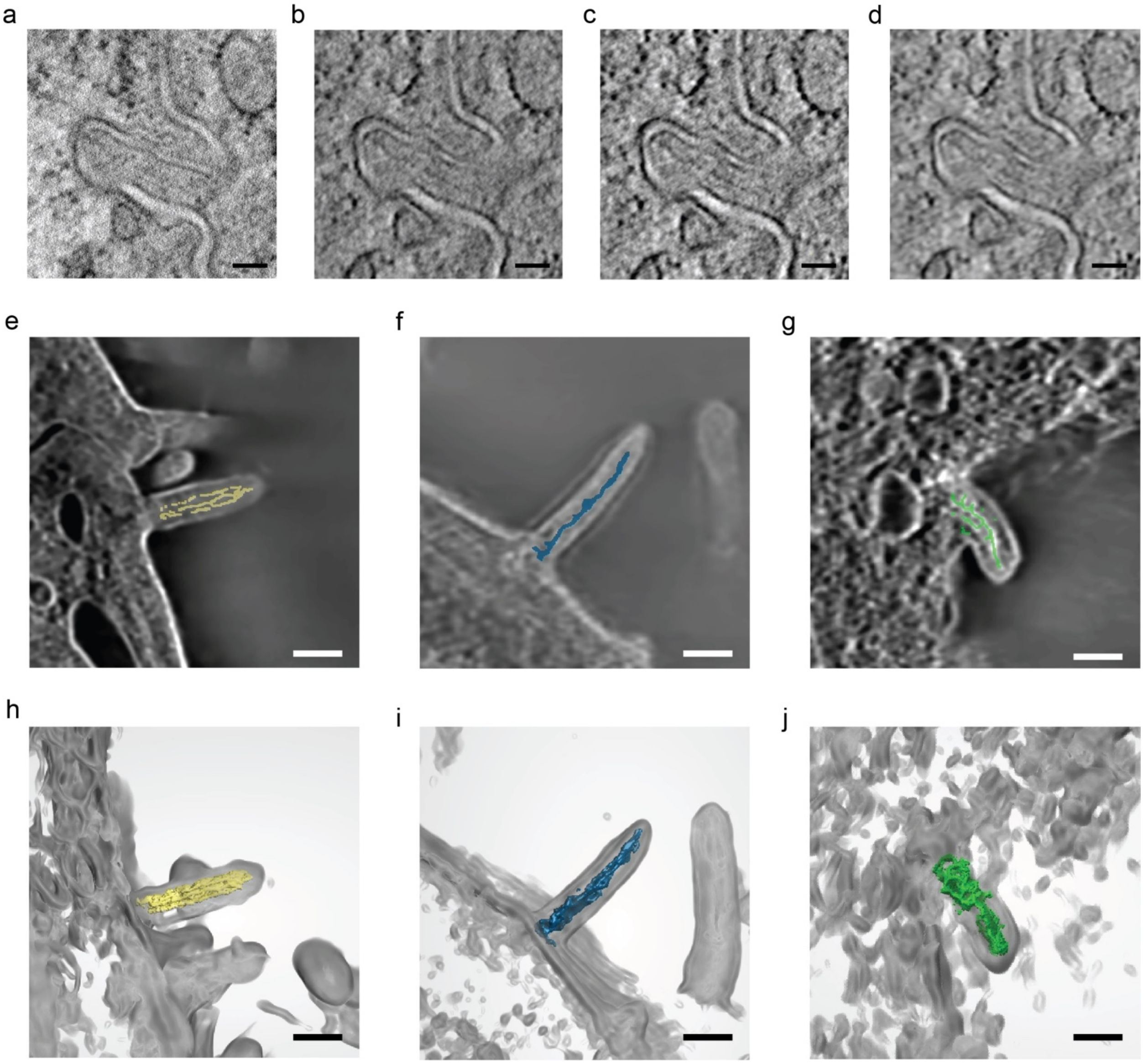


**Supplementary Fig. 5 |** Actin filaments reconstructed using **a,** IMOD and restored with **b,** CryoCARE, **c,** IsoNet2, and **d,** ICECREAM. Microvilli were selected to validate actin analysis pipeline due to their stereotypical actin organization characteristics. **e, f, g,** 3 different microvilli, from 3 different sections, with 3 different curvatures were selected and the actin was segmented. **h, i, j,** 3D rendered actin fibers within the microvilli. Scale bars, (a-j), 100 nm.

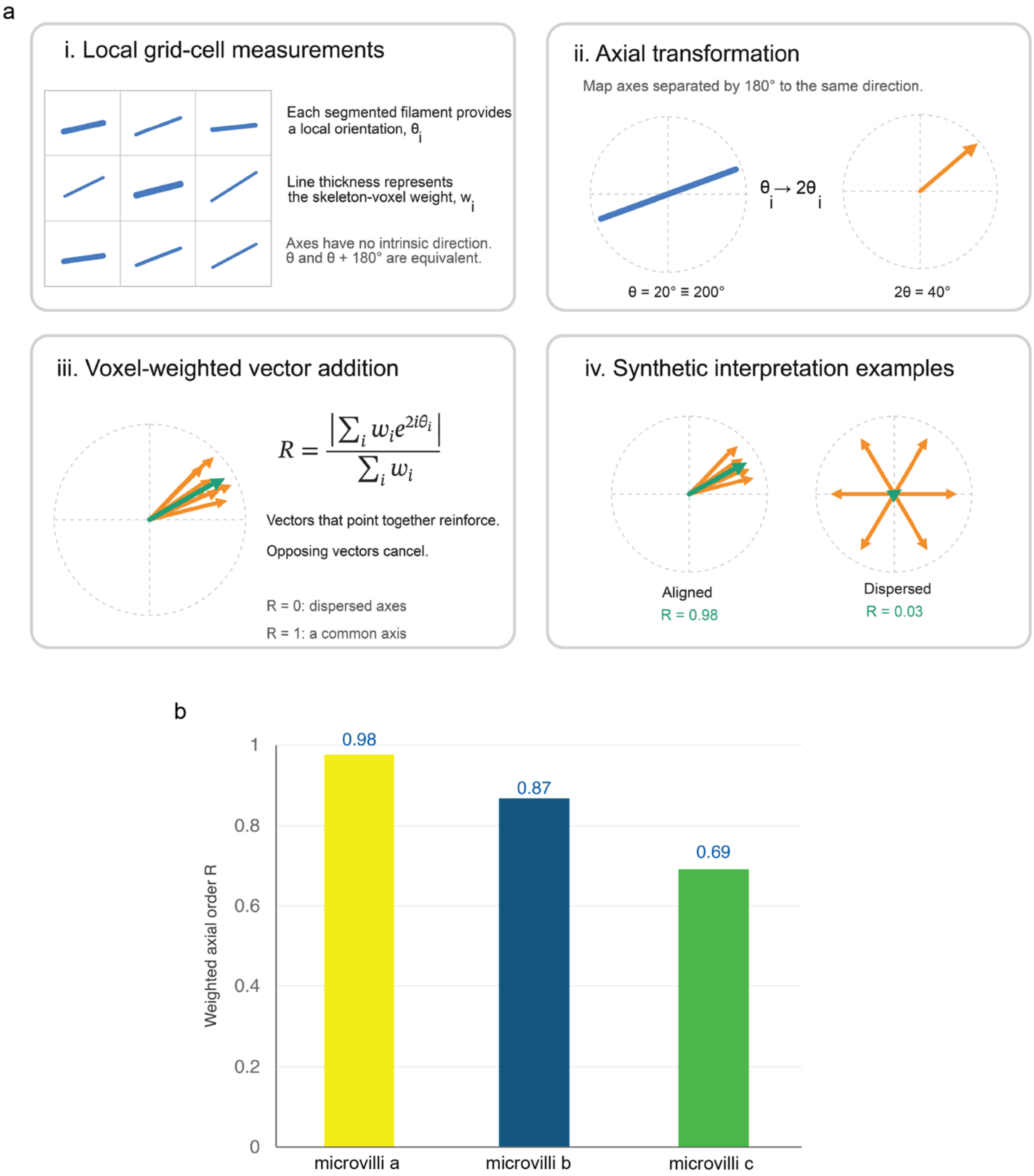


**Supplementary Fig. 6 | a,** Analysis pipeline that was used to validate the actin segmentation: local filament orientations ( $\theta_i$) are measured within individual grid cells. The examples and values in this panel are illustrative and do not represent experimental measurements. **b,** Projected axial order for the selected microvilli reflects the different curvatures seen on the 3D rendered microvilli in Supplementary Fig. 5.

**Supplementary Video 1 |** Animation of the 3D rendering shown in Fig. 6 e-g displaying fine actin organization within a large cellular volume.
